# Dental morphology and morphometrics of non-hadrosaurid ornithischian dinosaurs from the Dinosaur Park Formation of Alberta, Canada

**DOI:** 10.64898/2026.12.28.777142

**Authors:** Nathaniel E.D. Morley, Taia Wyenberg-Henzler, Michael Naylor Hudgins, Corwin Sullivan

**Affiliations:** Department of Biological Sciences, University of Alberta, Edmonton, AB, T6G 2E9, Canada; Department of Earth and Atmospheric Sciences, University of Alberta, Edmonton, AB, T6G 2E3, Canada; Department of Earth and Environmental Sciences, Rensselaer Polytechnic Institute, Troy, NY 12180, USA; Philip J. Currie Dinosaur Museum, Wembley, AB T0H 3S0, Canada

**Keywords:** Campanian, diet, palaeoecology, ecosystem, herbivory, Laramidia, niche partitioning

## Abstract

Ornithischian dinosaurs played an important role in Campanian ecosystems of Laramidia, accounting for the majority of dinosaur fossil discoveries. However, our understanding of ornithischian palaeoecology and biogeography has been limited by the fact that ornithischians, which are often represented by teeth in microsites, have conservative dental morphologies. Previous studies documenting and analyzing ornithischian dental variation have been either narrow in scope (limited to a few specimens or a clade) or extremely broad in scope (analyzing large-scale evolutionary trends across Ornithischia); there have been no such studies concerning ornithischians within an individual ecosystem, where competition should exert the greatest pressure on dental morphology. The present study seeks to address this gap by developing a qualitative and morphometric framework for identifying ornithischian teeth using taxa from the ecosystem preserved in the Dinosaur Park Formation of Alberta, Canada. Close examination revealed variations in ornithischian dental morphology that can be used to classify isolated teeth to a finer taxonomic resolution than previously recognized. Morphometric analyses supported these results, finding significant separation among ornithischian teeth at both coarse and fine levels of taxonomic resolution. Thus, a combined qualitative and morphometric approach can be used to help identify isolated ornithischian teeth found in microsites with considerable taxonomic precision, particularly within Ankylosauria and Ceratopsidae – two taxa with teeth that have been historically lumped into coarse taxonomic groupings. In turn, the precise identification of teeth can provide a means for testing hypotheses regarding palaeocommunity structure, as well as ornithischian biogeography and niche partitioning during the Campanian of Laramidia.

## 1 INTRODUCTION

The Dinosaur Park Formation (DPF) of southern Alberta, Canada is a sandy to muddy sedimentary rock unit predominantly deposited in an alluvial and coastal plain setting during the last major transgression of the Western Interior Seaway in the upper Campanian (76.5–74.8 Ma; Eberth, 2005). This formation contains some of the richest Laramidian vertebrate fossil assemblages of the Late Cretaceous, which are composed of a diverse array of taxa (Currie, 2005a). Numerically, ornithischian dinosaurs dominated this ecosystem, accounting for 90–97% of articulated dinosaurian remains recovered from the formation (Béland & Russell, 1978; Brinkman, 1990; Eberth, 1990; Baszio, 1997a; Brinkman et al., 1998; Brinkman et al., 2005; Ryan & Evans, 2005). The overall known diversity of Ornithischia is well-sampled in the DPF (Fig. 1), including body fossils representing the Ankylosauria (Ankylosauridae and Nodosauridae), Ceratopsia (Centrosaurinae, Chasmosaurinae, and Leptoceratopsidae), Hadrosauridae (Hadrosaurinae and Lambeosaurinae), Pachycephalosauridae, and Thescelosauridae (Orodrominae). However, research has demonstrated that such macrofossil assemblages are taphonomically biased against small-bodied vertebrates, leaving them underrepresented in the fossil record and limiting the value of the assemblages for palaeoecological reconstructions (O’Gorman & Hone, 2012; Brown et al., 2013a, b, 2021).

**FIGURE 1.**
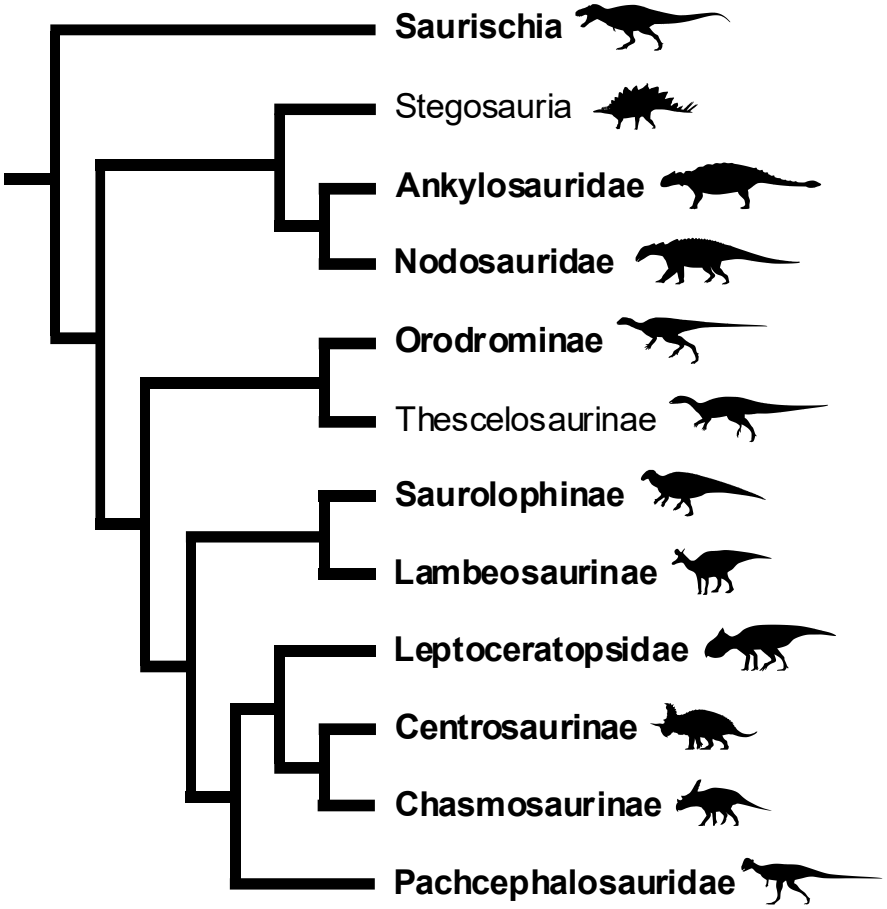
Cladogram of Ornithischia, redrawn and simplified from Sereno (1986) and Boyd (2015). Terminal taxa in bold are represented in the Dinosaur Park Formation. Silhouettes were acquired from PhyloPic (https://www.phylopic.org/); sources for individual silhouettes are listed in Table S11.

Vertebrate microfossil localities yield taxonomically diverse assemblages of disarticulated and disassociated vertebrate remains that are measured on the scale of millimetres or centimetres (Brinkman, 1990; Baszio, 1997a; Brinkman et al., 2005; Rogers & Kidwell, 2007). While microsites have biases of their own, such as those against large elements, they tend to preserve small elements, such as scales and teeth, from large taxa and are thus less prone to taphonomic size biases (Brinkman, 1990; Eberth, 1990; Brinkman et al., 2005; Rogers & Brady, 2010). As a result, microsites are important for community-scale palaeoecological reconstructions, as well as taxonomic studies on small-bodied vertebrates (Baszio, 1997a; Brinkman et al., 2004; Cullen et al., 2016; Gilbert et al., 2018; Divay et al., 2019). Isolated ornithischian teeth have been recovered from numerous microsites from the Upper Cretaceous of Laramidia, but they are often difficult to diagnose to the family level. This is largely due to the conservativism of ornithischian dental morphology, in that little intra- or inter-familial dental variation exists within Ornithischia (You & Dodson, 2004; Maryańska et al., 2004; Norman et al., 2004a–c; Vickaryous et al., 2004; Brown & Druckenmiller, 2011; Hudgins et al., 2022; Cross et al., 2025). Although Hadrosauridae and Ceratopsidae have derived dentitions relative to other ornithischians, dental morphology is conserved within each of the two families (Dodson et al., 2004; Horner et al., 2004; Mallon & Anderson, 2014b). Improving methods for identifying isolated ornithischian teeth could allow for more precise community-scale paleoecological reconstructions using microsites.

Morphometrics are a class of statistical techniques that can help distinguish biological features with similar morphologies (Hammer & Harper, 2024). Morphological data for the feature are captured, typically in the form of linear measurements or geometric landmarks, and transformed to control for non-shape elements of morphology (i.e., size, orientation, and translation). Dimension-reduction techniques, such as ordinations, can then be used to simplify the shape data and visualize any separation among groups, and multivariate statistics can be used to identify whether these separations are statistically significant. Morphometrics have been utilized to understand the morphological variation in a wide variety of biological features in both extant and extinct organisms, including brachiopod valves (Bose et al., 2011), gastropod apertures (Barclay et al., 2024; Morley et al., 2026a), arachnid flagella (Kallal et al., 2022), and dinosaur skulls (Mallon & Anderson, 2013, 2014a; Wyenberg-Henzler, 2022). Morphometrics have proven particularly effective at distinguishing vertebrate teeth and have been used to analyze dental variation in sharks (Bazzi et al., 2018, 2021), bony fishes (Gauchey et al., 2014; Dieleman et al. 2015), aetosaurs (Keeble, 2025), mammals (Calede & Glusman, 2017; Wyatt et al., 2021), and theropod dinosaurs (Larson, 2008; Buckley et al., 2010; Larson & Currie, 2013; Marques et al., 2025; Ősi et al. 2025).

Recent studies have closely examined dental variation within or between certain ornithischian groups (Tanoue et al., 2009; Brown & Druckenmiller, 2011; Mallon & Anderson, 2014b; Penkalski, 2018; Hudgins et al., 2022); however, there have been relatively few comparative studies across Ornithischia as a whole, and most of the broad-scale analyses that have been carried out were purely qualitative in nature (Sereno, 1986; Baszio, 1997b; Peng et al., 2001; Amiot et al., 2010). Cross et al. (2025) recently tested whether “basal” ornithischian teeth (i.e., foliodont teeth typical of ankylosaurids, “nodosaurids”, stegosaurids, pachycephalosaurids, and thescelosaurids) can be classified to the family level using linear and geometric morphometrics. They found that neither method was able to confidently categorize teeth, and they cautioned that morphometrics should be used in conjunction with discrete traits, such as the presence of a basal cingulum and enamel fluting, to develop hypotheses on the affinity of isolated teeth. However, Cross et al. (2025) surveyed taxa from throughout the Cretaceous period (and even included a few Late Jurassic taxa), so the scope of their study might be too large to capture morphological patterns arising from temporally restricted ecological processes, such as dietary niche partitioning. Dietary niche partitioning refers to the process whereby different taxa pursue unique dietary preferences and feeding strategies to avoid mutual competition, and this phenomenon has been invoked as the primary reason for the sympatric coexistence of many large-bodied herbivores within Laramidia (Mallon & Anderson, 2013, 2014a, b; Wyenberg-Henzler et al., 2021, 2022; Hudgins et al., 2022). If the various clades of herbivorous ornithischian taxa indeed avoided mutual competition as a result of divergent dietary preferences and feeding strategies, then dental morphology should show particularly clear variation among sympatric and contemporaneous taxa from different clades.

This study identifies variations in ornithischian dental morphology by surveying the *in situ* teeth of various ornithischian clades from the DPF using qualitative and statistical methods (Table 1). Although present in the DPF, hadrosaurids were excluded from this analysis due to their unique tooth morphology and mode of dental replacement (Baszio, 1997b; Horner et al., 2004). All the taxa included in the study were present in the DPF (Table 1), and the megaherbivores (*A. inceptus*, *E. rugosidens*, *Ce. apertus*, and *Ch. russelli*) coexisted in Megaherbivore Assemblage Zone (MAZ)-1a in the lowermost DPF (Mallon et al., 2012; Mallon, 2019). Although selecting taxa from a relatively narrow geographic and temporal range limited the number of individuals suitable for analysis (Table 2), this sampling regimen reduced the likelihood of introducing additional within-group variation caused by trends in dental evolution within clades over time. Furthermore, choosing roughly sympatric and contemporaneous taxa increased the probability that they interacted ecologically with one another, and thus would show dental morphologies conducive to niche partitioning.

**TABLE 1.** Classification and provenances of taxa included in this study.

| **Taxon** | **Fine taxonomic classification** | **Coarse taxonomic classification** | **Geologic formation** | **Age** | **References** |
|---|---|---|---|---|---|
| *Anodontosaurus inceptus* | Ankylosauridae | Ankylosauria | DPF | Campanian | Penkalski, 2018 |
| *Edmontonia rugosidens* | Nodosauridae | Ankylosauria | AF, DPF, FF, JRF, TMF | Campanian | Gilmore, 1930; Vickaryous et al., 2004; Brown et al., 2013a |
| Orodrominae *incertae sedis* | Orodrominae | Thescelosauridae | DPF | Campanian | Brown et al., 2013a, b |
| *Stegoceras validum* | Pachycephalosauridae | Pachycephalosauria | DPF, HCF, JRF, OF | Campanian | Lambe, 1902, 1918; Maryańska et al., 2004; Brown et al., 2013a; Hudgins et al., 2022 |
| *Unescoceratops koppelhusae* | Leptoceratopsidae | Leptoceratopsidae | DPF | Campanian | Ryan & Currie, 1998; Ryan et al., 2012; Brown et al., 2013a |
| *Centrosaurus apertus* | Centrosaurinae | Ceratopsidae | DPF | Campanian | Lambe, 1904; Dodson et al., 2004; Brown et al., 2013a |
| *Chasmosaurus russelli* | Chasmosaurinae | Ceratopsidae | DPF | Campanian | Sternberg, 1940; Dodson et al., 2004; Brown et al., 2013a |

*Note*. Geologic formation abbreviations: AF, Aguja Formation; DPF, Dinosaur Park Formation; FF, Ferris Formation; HCF, Horseshoe Canyon Formation; JRF, Judith River Formation; OF, Oldman Formation; TMF, Two Medicine Formation.

**TABLE 2.** Specimens and tooth counts used for the qualitative and morphometric components of the study. Not all teeth were suitable for morphometric analysis due to weathering or obstruction in photographs.

| **Taxon** | **Referenced specimen** | **Specimen description** | **Number of teeth for qualitative analysis** | **Number of teeth for morphometric analysis** |
|---|---|---|---|---|
| *Anodontosaurus inceptus* | TMP 1997.132.0001 | Articulated cranium (including lmx, rmx) | mx = 8 | mx = 5 |
| *Edmontonia rugosidens* | TMP 1998.098.0001 | Partially articulated cranium (including rdt, rmx) | dt = 5; mx = 6 | dt = 5; mx = 6 |
| Orodrominae *incertae sedis* | TMP 1997.128.0002 | rdt | dt = 10 | dt = 1 (segmented) |
| *Stegoceras validum* | UALVP 2 | Mostly articulated cranium (including ldt, rdt, lmx, rmx, lpm, rpm) | dt = 7; mx = 28; pm = 5 | dt = 5; mx = 25; pm = 5 |
| *Unescoceratops koppelhusae* | TMP 1995.012.0006 | ldt | dt = 5 | dt = 5 |
|  | TMP 1974.010.0031 | rdt fragment | dt = 1 | dt = 0 |
| *Centrosaurus apertus* | TMP 1997.085.0001 | Articulated cranium (including lmx, rmx) | mx = 47 | mx = 17 |
|  | TMP 1999.055.0168 | ldt | dt = 18 | dt = 10 |
| *Chasmosaurus russelli* | TMP 1981.019.0175 | Partially articulated cranium (including rmx) | mx = 23 | mx = 3 |
|  | UALVP 40 | Partially articulated cranium (including lmx) | mx = 12 | mx = 3 |

*Note*. Anatomical abbreviations: dt, dentary; mx, maxilla; pm, premaxilla. Sides are indicated with either an l (left) or r (right) preceding the abbreviation.

### 1.1 Institutional abbreviations

TMP – Royal Tyrrell Museum of Palaeontology, Drumheller, Alberta; UALVP – Laboratory for Vertebrate Paleontology, University of Alberta, Edmonton, Alberta

## 2 MATERIALS AND METHODS

### 2.1 Specimens and tooth description

To document qualitative differences in ornithischian dental morphology, well-preserved *in situ* teeth were described from a variety of readily identifiable specimens. These included worn and unworn teeth of *Anodontosaurus inceptus*, *Edmontonia rugosidens*, *Stegoceras validum*, *Unescoceratops koppelhusae, Centrosaurus apertus*, and *Chasmosaurus russelli* (Table 2). The selected specimens are accessible for research and have well-preserved teeth, although some specimens only possess teeth from either the upper or lower jaws (Table 2). Unless otherwise defined, descriptive terminology was based on the system proposed by Hendrickx et al. (2015).

Although orodromine material, including isolated teeth, has been described from the DPF, these specimens are not diagnostic to a generic level (Brown et al., 2013b). TMP 1997.128.0002 is an orodromine dentary collected from Dinosaur Provincial Park and is the only described element to contain *in situ* teeth (Brown et al. 2013b). In addition to the broken and weathered roots exposed in eight of the ten alveoli, the dentary possesses two partially erupted teeth. The dentary was scanned by Dr. Caleb Brown in Dr. Jason Anderson’s lab at the Foothills Medical Centre (University of Calgary, Foothills Campus) with a SkyScan 1173 high energy µCT scanner (C. Brown, personal communication, Jan. 24, 2024). The scan was performed using a 1.0 mm aluminum filter, a source voltage of 100 kV, a source current of 62 μA, and a resolution of 34.08 μm/voxel. The scan data were reconstructed using NRecon v. 1.6 (build 24) software, and 903 slices were produced in a compressed JPG format. Of the two partially erupted teeth, only one was completely formed within the dentary. The complete tooth was segmented from the µCT data using *Dragonfly* v. 2022.2 for Windows (Comet Technologies Canada Inc, 2022).

### 2.2 Linear and angular measurements

This study uses the morphometric tooth measurements defined by Hudgins et al. (2022), which were modified from Buckley et al. (2010) and Hendrickx et al. (2015). Eleven linear measurements and one angular measurement (Fig. 2; Table 3) were taken from scaled digital photographs of the specimens referenced above using the image analysis program *ImageJ*. *ImageJ* allows for accurate and precise measurements of specimens that cannot be measured manually due to very small size, fragility, or accessibility challenges (Schneider at al., 2012). This study used *ImageJ* to facilitate a consistent approach that did not risk damaging the more fragile specimens (e.g., *Anodontosaurus*, TMP 1997.132.0001). This method was also used by Hudgins et al. (2022) to collect morphometric tooth data from *Stegoceras validum* (UALVP 2), allowing those measurements to be included in the dataset for the present study.

**FIGURE 2.**
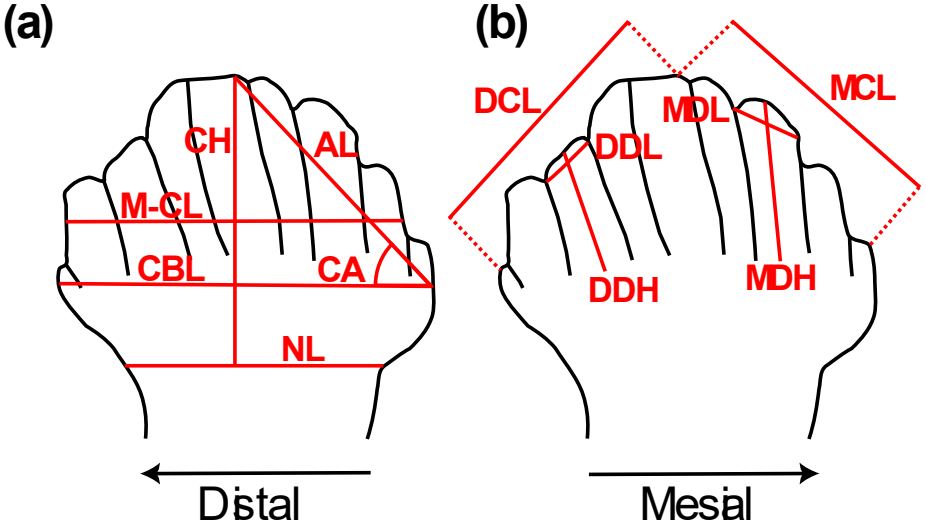
Morphometric crown (a), as well as denticle and carina (b), measurements used in this study, illustrated using a dentary tooth from *Edmontonia rugosidens* in buccal view. Abbreviations: AL, apical length; CA, crown angle; CBL, crown base length; CH, crown height; DCL, distal carina length; DDH, distal denticle height; DDL, distal denticle length; M-CL, mid-crown length; MCL, mesial carina length; MDH, mesial denticle length; MDL, mesial denticle length; NL, neck length.

**TABLE 3.**
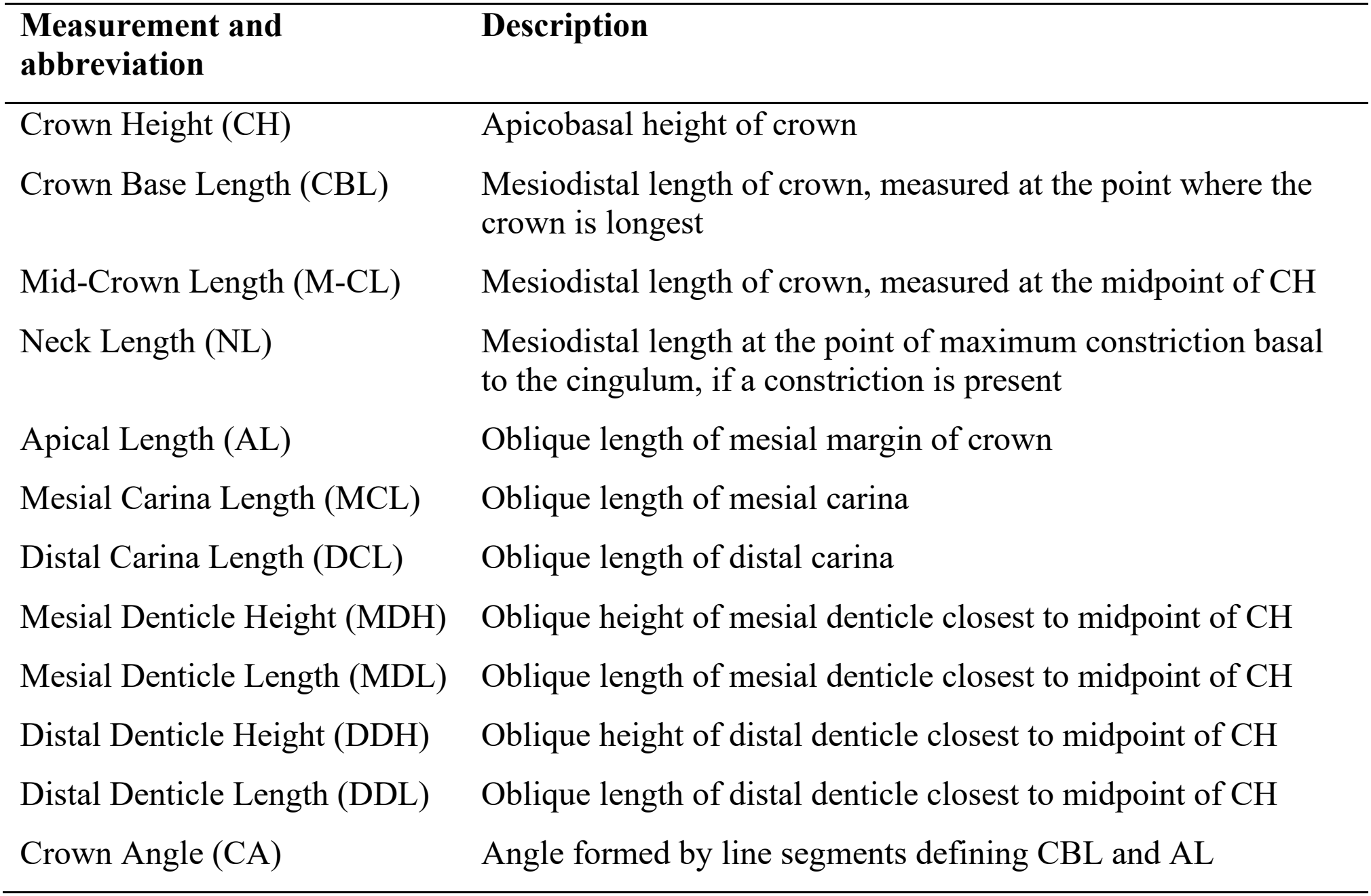
Abbreviations and descriptions of the linear measurements used in this study, modified from Hudgins et al. (2022).

| **Measurement and abbreviation** | **Description** |
|---|---|
| Crown Height (CH) | Apicobasal height of crown |
| Crown Base Length (CBL) | Mesiodistal length of crown, measured at the point where the crown is longest |
| Mid-Crown Length (M-CL) | Mesiodistal length of crown, measured at the midpoint of CH |
| Neck Length (NL) | Mesiodistal length at the point of maximum constriction basal to the cingulum, if a constriction is present |
| Apical Length (AL) | Oblique length of mesial margin of crown |
| Mesial Carina Length (MCL) | Oblique length of mesial carina |
| Distal Carina Length (DCL) | Oblique length of distal carina |
| Mesial Denticle Height (MDH) | Oblique height of mesial denticle closest to midpoint of CH |
| Mesial Denticle Length (MDL) | Oblique length of mesial denticle closest to midpoint of CH |
| Distal Denticle Height (DDH) | Oblique height of distal denticle closest to midpoint of CH |
| Distal Denticle Length (DDL) | Oblique length of distal denticle closest to midpoint of CH |
| Crown Angle (CA) | Angle formed by line segments defining CBL and AL |

### 2.3 Data estimation and multivariate analyses

Prior to analysis, the eleven linear measurements were log-transformed to linearize the relationships among them. However, certain measurements (e.g., NL) could not be taken for ceratopsids and were thus scored as zero; to make it possible for these values to be log-transformed, an arbitrarily small value of 0.001 was added to each linear measurement prior to log-transformation following the procedures of Corruccini (1987) and Hudgins et al. (2022). The transformed linear dataset was then combined with the raw angular measurements, and missing values were estimated using a Bayesian principal components analysis (BPCA). We opted to use BPCA as Brown et al. (2012) found it to be the most accurate method for estimating morphometric data. The estimated linear values were size corrected by regressing the measurement of interest against CBL, here acting as a proxy for size, using ordinary least squares (OLS) regression. The resultant residuals (i.e., the remaining variation in the data not explained by the size correction) of the ten measurements corrected against CBL were retained for subsequent analysis. CBL was selected as the size proxy due to the relatively low degree of mesiodistal wear along the base of ornithischian teeth (Mallon & Anderson, 2014a; Hudgins et al., 2022). We opted to use OLS regression instead of reduced major axis (RMA) regression, another common regression technique, as OLS provides more biologically meaningful representations of variation when the model residuals are being evaluated as data (Smith, 2009).

Canonical variates analysis (CVA) and one-way permutational multivariate analysis of variance (PERMANOVAs) were used to analyze the morphometric data. CVA is an ordination technique that projects multivariate data onto a morphospace having two or more dimensions while maximizing the separation among three or more groups specified *a priori*, and a confusion matrix can be used to test hypotheses of separation among the specified groups (Hammer & Harper, 2024). CVA was used to visualize the total multivariate separation among taxa based on the ten linear measurements of dental morphology. PERMANOVA is a non-parametric statistical test based on a distance matrix designed to test for variation among groups in the context of a multivariate analysis (Hammer & Harper, 2024). PERMANOVAs were conducted using the Mahalanobis distance measure (Mahalanobis, 1936) due to its robusticity when handling data that are not spherically symmetric. We performed a one-way omnibus PERMANOVA directly on the ten linear measurements to test for morphometric separation among ornithischian teeth based on taxonomy, although we removed the orodromine material from this analysis due to the small sample size (*n* = 1). If the omnibus PERMANOVA identified a significant separation in tooth shape among all taxa, we performed post hoc pairwise PERMANOVAs to identify significance between pairwise combinations of groups. Holm corrections (Holm, 1979) were applied to the *p*-values recovered from the post hoc tests to control for the family-wise error rate inherent in multiple comparisons.

Both the CVA and the PERMANOVAs were run twice: once at a coarse taxonomic level, and again at a fine taxonomic level (Table 1). Sample size was insufficient to permit exploration of even finer levels of taxonomic resolution. To test whether the inclusion of ceratopsids influenced the dataset due to their derived tooth morphologies, the entire procedure (i.e., data estimation, data normalization, and CVA and PERMANOVAs at both taxonomic levels) was repeated with ceratopsids excluded from the dataset.

All data transformation, ordinations, and statistical analyses were conducted in *R* v. 4.5.2 (R Core Team, 2023) using *RStudio* v. 2025.9.2-418 (Posit Team, 2023). Packages used for this analysis are reported in Table S1. A copy of the data and code required to replicate the morphometric analysis are publicly accessible on a permanent repository on Borealis-Dataverse (Morley et al., 2026b).

## 3 RESULTS

### 3.1 Descriptions

#### 3.1.1 *Anodontosaurus inceptus* (Ankylosauria, Ankylosauridae)

The maxillary teeth of *Anodontosaurus inceptus* are typical of the Ankylosauria, being characterized by a buccolingually compressed, foliodont morphology (Fig. 3a, b; Table 4; see also Coombs, 1978; Baszio, 1997b; Vickaryous & Russell, 2003; Vickaryous et al., 2004; Cross et al., 2025). The crowns are low and broad, with average CH, CBL, and CA measurements of 5.1 mm, 6.5 mm, and 51°, respectively. The blunt apical denticles have a slight buccal curve, although not nearly to the extent observed in *Stegoceras validum* and other pachycephalosaurids (c.f., Fig. 3h–k; Table 4; see also Maryańska et al., 2004; Hudgins et al., 2022). The long mesial carina bears 6-9 denticles, and the short distal carina bears 4-6 denticles. Each denticle is blunt, conical, and associated with a pronounced, crescentic ridge that extends basally for approximately one quarter CH. This is similar to the condition observed in the maxillary teeth of thescelosaurids, although the ridges on thescelosaurid teeth tend to be more convergent and extend nearly to the base of the crown (Boyd, 2014; Hudgins et al., 2022). The enamel has a fluted texture near the base of the crown but becomes smoother apically (Penkalski, 2018). The buccal cingulum is an ill-defined basal swelling of the crown, and the lingual cingulum forms a well-defined eminence that is split into mesial and distal lobes (Penkalski, 2018). This contrasts with the cingulum observed in *Edmontonia rugosidens*, which forms a well-defined ridge that circumscribes the entire base of the crown (c.f., Fig. 3c–f; Table 4). A sharp constriction immediately basal to the cingulum leads into a long straight neck, typical of ankylosaurs (Coombs, 1978; Vickaryous et al., 2004). Although similar in overall crown morphology, teeth of *A. inceptus* can be distinguished from those of *S. validum* based on the lack of a pronounced ridge associated with the apical denticle that forms a ‘primary ridge’ (c.f., Figs. 3h,j, k, 4; Table 4; see also Baszio, 1997b; Maryańska et al., 2004; Hudgins et al., 2022). Penkalski (2018) presented a detailed review of interspecific variation in ankylosaurid dental morphology.

**FIGURE 3.**
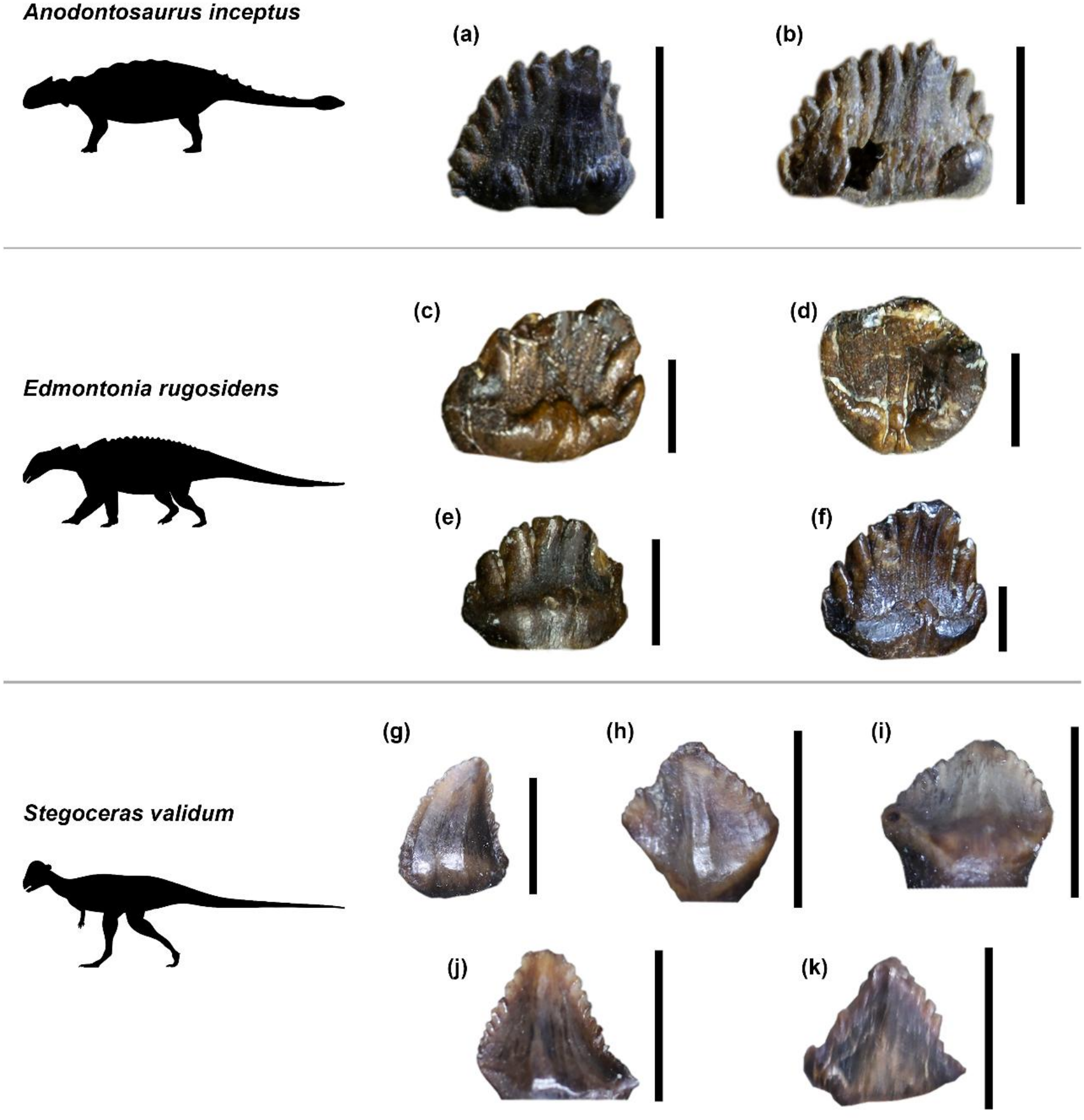
Tooth morphologies of the non-ceratopsian ornithischians described in this study. Typical morphologies of the mesial (a) and distal (b) maxillary teeth of *Anodontosaurus inceptus*; the mesial (c) and distal (d) maxillary, and mesial (e) and distal (f) dentary teeth of *Edmontonia rugosidens*; and the premaxillary (g), mesial (h) and distal (i) maxillary, and mesial (j) and distal (k) dentary teeth of *Stegoceras validum*. Silhouettes were acquired from PhyloPic (https://www.phylopic.org/); sources for individual silhouettes are listed in Table S11. Mesial is to the left, distal is to the right. Scale bars = 5 mm.

**FIGURE 4.**
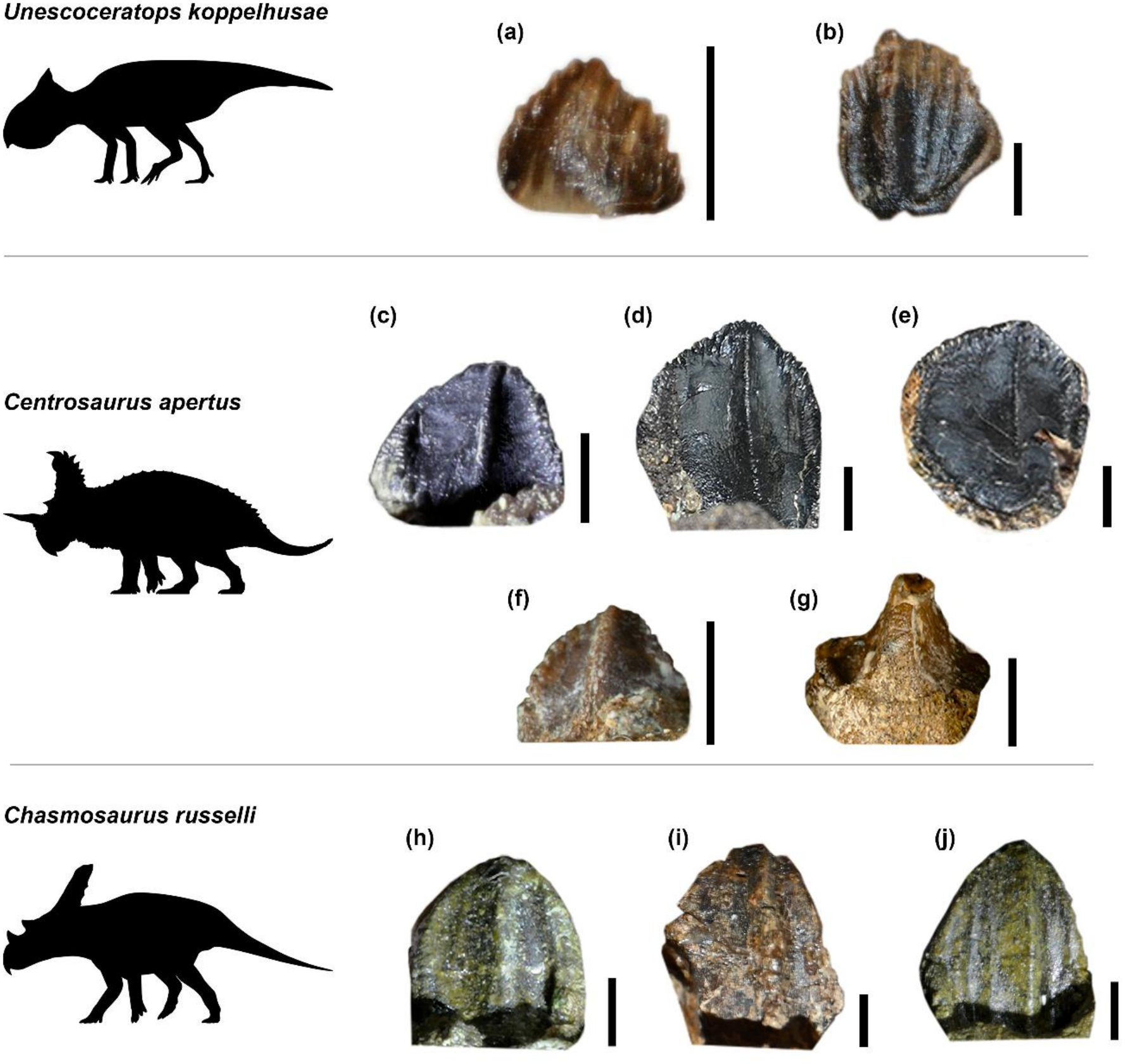
Tooth morphologies of the ceratopsian ornithischians described in this study. Typical morphologies of the mesial (a) and distal (b) dentary teeth of *Unescoceratops koppelhusae*; the mesial (c), intermediate (d), and distal (e) maxillary, and the mesial (f) and distal (g) dentary teeth of *Centrosaurus apertus*; and the mesial (h), intermediate (i), and distal (j) maxillary teeth of *Chasmosaurus russelli*. Silhouettes were acquired from PhyloPic (https://www.phylopic.org/); sources for individual silhouettes are listed in Table S11. Maxillary teeth figured in buccal view; dentary teeth are figured in lingual view. Mesial is to the left, distal is to the right. Scale bars = 5 mm.

**TABLE 4.** Summary of qualitative morphological differences among different ornithischian taxa from the DPF based on the results of this study and Hudgins et al. (2022). Descriptive terminology borrowed from Hendricx et al. (2015).

| **Taxon** | **Element** | **Overall shape** | **Cingulum** | **Neck constriction** | **Apex** | **Denticles** | **Primary ridge** | **Ornamentation** | **Enamel texture** |
|---|---|---|---|---|---|---|---|---|---|
| *Anodontosaurus inceptus* | Maxilla | Foliodont, buccolingually compressed | Weak swelling (buccal surface); split into pronounced mesial and distal lobes (lingual surface) | Present | Blunt, slight buccal curve | 6-9 (mesial), 4-6 (distal) | Absent | Short, crescentic ridges associated with denticles | Fluted basally, smoother apically |
| *Edmontonia rugosidens* | Maxilla | Mesial morph: foliodont and bulbous<br>Distal morph: tall and narrow | Pronounced, circumscribes base of crown | Present | Blunt | 4 (mesial), 3 (distal) | Absent | Ridges associated with denticles extend apicobasally to cingulum | Smooth, roughened around cingulum |
|  | Dentary | Mesial morph: foliodont and bulbous<br>Distal morph: tall and narrow | Pronounced, circumscribes base of crown | Present | Blunt | 4 (mesial), 3 (distal) | Absent | Ridges associated with denticles extend apicobasally to cingulum | Smooth, roughened around cingulum |
| Orodrominae *incertae sedis* | Dentary | Foliodont with pronounced distal recurve | Weak, bulbous basal swelling | Present | Pointed and distal recurve | 8 (mesial), 7 (distal) | Low and swollen | Absent | Unknown |
| *Stegoceras validum* | Premaxilla | Bulbous and buccolingually compressed | Absent, bulbous basal swelling | Present | Pointed and distally recurved | 8 (mesial), 9-11 (distal) | Weak | Absent | Smooth |
|  | Maxilla | Broad and buccolingually compresed | Present | Present | Pointed and recurved | 6-8 (mesial and distal) | Weak | Absent | Smooth |
|  | Dentary | Mesial morph: caniniform<br>Distal morph: broad | Mesial morph: weak<br>Distal morph: pronounced | Present | Mesial morph: pointed and recurved<br>Distal morph: pointed and vertical | Mesial morph: 6-9 (mesial), 9 (distal)<br>Distal morph: 4-9 (mesial), 9 (distal) | Absent | Small, weak ridges associated with denticles | Smooth |
| *Unescoceratops koppelhusae* | Dentary | Mesial morph: foliodont and bulbous<br>Distal morph: foliodont and buccolingually compressed | Mesial morph: swollen<br>Distal morph: well-defined, extends to apically to broadest point of crown, V-shaped | Present | Pointed and vertical | 5-6 (mesial), 4-9 (distal) | Mesial morph: low and swollen<br>Distal morph: prominent and gracile | Mesial morph: short crescentic ridges associated with denticles<br>Distal morph: Short crescentic ridges associated with denticles (mesial carina), short ridges with long secondary ridges associated with 2<sup>nd</sup> and 4<sup>th</sup> denticle (distal carina) | Mesial morph: irregular<br>Distal morph: veined (lingual surface) |
| *Centrosaurus apertus* | Maxilla | Mesial morph: small and arcuate<br>Intermediate and distal morphs: large and arcuate | Well-defined, extends apically to broadest point of crown, lateral ridges describe U-shape | Absent | Blunt, lingually curved | 4-8 (mesial), 4-6 (distal) | Pronounced and gracile | Short ridges associated with denticles on lingual and buccal surfaces | Smooth, crenulated on primary and lateral ridges (buccal); absent (lingual) |
|  | Dentary | Arcuate; small to large increasing in size distally | Well-defined, extends to apically to broadest point of crown, lateral ridges describe U-shape | Absent | Pointed, buccally curved | 4-6 (mesial); unknown (distal) | Pronounced and robust | Short ridges associated with denticles on lingual and buccal surfaces of mesial carina | Absent (buccal); smooth, crenulated on primary and lateral ridges (lingual) |
| *Chasmosaurus russelli* | Maxilla | Mesial morph: small and arcuate<br>Intermediate morph: large and triangular<br>Distal morph: medium and triangular | Forms lateral ridges that follow the margins of the tooth until they start to converge on the apex; lateral ridges prominent mesially and reduced distally | Absent | Pointed, lingually curved | Absent | Pronounced and robust | Absent on buccal surface, short ridges not associated with denticles on lingual surface in mesial teeth | Smooth (buccal); absent (lingual |

Only one dental morphotype was identified in TMP 1997.123.0001, suggesting *Anodontosaurus inceptus* was homodontous, as is typical of ankylosaurids (Fig. 3a, b; see also Coombs, 1978; Vickaryous & Russell, 2003; Vickaryous et al., 2004; Ősi et al., 2017; Penkalski, 2018).

#### 3.1.2 *Edmontonia rugosidens* (Ankylosauria, Nodosauridae)

The maxillary and dentary teeth of *Edmontonia rugosidens* also display the buccolingually compressed, foliodont morphology typical of Anklyosauria (Fig. 3c–f; Table 4; see also Gilmore, 1930; Russell, 1940; Coombs, 1978; Baszio, 1997b; Vickaryous & Russell, 2003; Vickaryous et al., 2004). Both the mesial and distal carinae are straight in profile and denticulate, with the mesial carina bearing four denticles and the distal bearing three, and the carinae unite at a blunt apical denticle (Gilmore, 1930; Russell, 1940; Carpenter, 1990). The ridges associated with the denticles are prominent and terminate near the base of the crown (Carpenter, 1990), similar to the condition seen in the maxillary teeth of many thescelosaurids (Norman et al., 2004a; Boyd, 2014; Barta & Norell, 2021; Hudgins et al., 2022) but in contrast to the shorter ridges present in *Anodontosaurus inceptus* (c.f., Fig. 3a, b; Table 4). The base of the crown is circumscribed by a distinct cingulum. The enamel has a smooth texture that roughens around the cingulum (Gilmore, 1930; Russell, 1940). Immediately basal to the cingulum is a distinct neck constriction leading into a long straight root (Gilmore, 1930; Russell, 1940; Coombs, 1978; Vickaryous et al., 2004). The neck is circular in cross-section (Gilmore, 1930). The teeth of *E. rugosidens* can be easily distinguished from those of *Stegoceras validum* based on the lack of a distinct buccal curve and apicobasal ridge (c.f., Fig. 3h, j, k; Table 4; see also Baszio, 1997b; Maryańska et al., 2004; Hudgins et al., 2022). Carpenter (1990) provided a review of interspecific variation in nodosaurid dental morphology.

Two dental morphotypes were identified in TMP 1998.098.0001. The mesial teeth are relatively short and broad, with average CH, CBL, and CA values of 6.8 mm, 7.9 mm, and 46°, respectively (Fig. 3c, e). The mesial teeth also possess a less pronounced cingulum and is only lightly to moderately worn. The mesial teeth of *E. rugosidens* are morphologically similar to the mesial and distal teeth of *A. inceptus*, but the teeth are more bulbous in *E. rugosidens* and bear ridges associated with the denticles, which extend far basally as noted above (c.f., Fig 3a, b; Table 4). In contrast, the distal teeth are entirely distinct from the teeth of *A. inceptus* in being tall and comparatively narrow, with mean CH, CBL, and CA values of 10.6 mm, 10.8 mm, and 50° (Fig. 3d, f). The mesial and distal morphotypes are both present on the maxilla and dentary, making the upper and lower jaws both pseudoheterodont (Gilmore, 1930).

#### 3.1.3 Orodrominae *incertae sedis*

Brown et al. (2013b) described the teeth of TMP 1997.128.0002 based on partially erupted crowns and fragmented roots. This study elaborates on the original description by describing features elucidated by the micro-CT scan and adding comparative notes to other ornithischian taxa (Data S1; Table 4).

The dentary tooth segmented from TMP 1997.128.0002 is foliodont in overall morphology but has a pronounced recurve like that of the premaxillary and mesial dentary teeth of the pachycephalosaurid *Stegoceras validum* (c.f., Fig. 3g, j; Table 4; see also Hudgins et al., 2022). On the orodromine tooth, the mesial carina bears approximately eight blunt denticles while the distal carina bears seven; the premaxillary teeth of *S. validum* also bear eight mesial denticles, but have 9-11 distal denticles, while the mesial dentary teeth bear 6-9 mesial and nine distal denticles (c.f., Fig. 3g, j; Table 4; see also Hudgins et al., 2022). The basal portion of the distal carina is lingually deflected, giving the tooth a sigmoidal outline in apical view (Brown et al., 2013b). Unlike the other non-ceratopsid taxa discussed in this study, TMP 1997.128.0002 lacks distinct ridges associated with the mesial and distal denticles (Brown et al., 2013b), although the apical denticle is associated with a prominent apicobasal ridge, similar to that of pachycephalosaurs (c.f., Fig 3h, j, k; Table 4; see also Perle et al., 1982; Baszio, 1997b; Maryańska et al., 2004; Hudgins et al., 2022). The apicobasal ridge is low and swollen, making it easily distinguishable from the sharp, well-defined primary ridge of ceratopsians (c.f., Fig. 4; Table 4; see also Ostrom, 1966; Baszio, 1997b; Ryan & Currie, 1998; Dodson et al., 2004; Ryan et al., 2012; Mallon & Anderson, 2014b). Immediately apical to the neck constriction, the tooth bears a weak cingulum formed by a mesiodistal and buccolingual swelling of the crown, which is distinct from the well-defined ridge seen in most ankylosaur teeth (c.f., Fig. 3a–f; Table 4; see also Gilmore, 1930; Coombs, 1978; Carpenter, 1990; Baszio, 1997b; Vickaryous & Russell, 2003; Vickaryous et al., 2004; Mallon & Anderson, 2014b; Penkalski, 2018).

By combining information from the partially erupted tip of the tooth described herein and the base of a broken one, Brown et al. (2013b) inferred the presence in TMP 1997.128.0001 of a distinct dental morph that was triangular in profile and possessed a prominent, ring-like cingulum (c.f., Brown et al., 2013:fig. 11). Numerous isolated orodromine teeth from the Belly River Group share this morphology and presumably represent the same unnamed taxon as TMP 1997.128.0001. Given that other thescelosaurids, such as *Haya griva*, *Orodromeus makelai*, and *Thescelosaurus neglectus*, possess pseudoheterodont dentary arcades (Scheetz, 1999; Boyd, 2014; Barta & Norell, 2021; Hudgins et al., 2022), it is likely that TMP 1997.128.0001 displayed a similar condition when intact, such that the mesial teeth were recurved and the distal teeth more triangular.

#### 3.1.4 *Stegoceras validum* (Pachycephalosauria, Pachycephalosauridae)

Hudgins et al. (2022) extensively described the anatomy of, and variation in, premaxillary, maxillary, and dentary teeth of *Stegoceras validum*. However, teeth of this taxon are illustrated here, and their key features are summarized for ease of reference (Fig. 3g–k; Table 4).

#### 3.1.5 *Unescoceratops koppelhusae* (Ceratopsia, Leptoceratopsidae)

*Unescoceratops koppelhusae* bears the foliodont dentary teeth typical of basal Neoceratopsia (Fig. 4a, b; Table 4; see also Baszio, 1997b; Ryan & Currie, 1998; You & Dodson, 2004; Tanoue et al., 2009; Ryan et al., 2012). These teeth are roughly as tall as they are broad, with average CH, CBL, and CA values of 9.8 mm, 9.0 mm, and 58°, respectively. The teeth of *U. koppelhusae* flare mesiodistally near the midpoint of the crown rather than near the base, distinguishing them from the teeth of ankylosaurs, thescelosaurids, and pachycephalosaurids (c.f., Fig. 3; Table 4; Data S1; see also Baszio, 1997b; Hudgins et al., 2022). Prominent, mesially offset primary ridges asymmetrically bisect the lingual faces of the teeth (Ryan & Currie, 1998; Ryan et al., 2012). The short mesial carina bears 5-6 small sharp denticles, while the long distal carina bears 4-9. In mesial teeth, each denticle has a short, crescentic associated ridge that converges upon the primary ridge. In distal teeth, the ‘secondary ridges’ (sensu Ryan et al., 2012) associated with the second and fourth denticles of the distal carina are long and nearly extend to the base of the tooth, while the ridges associated with the other denticles are short. This is distinct from the teeth of *Centrosaurus apertus* and *Chasmosaurus russelli,* which lack secondary ridges (c.f., Fig. 4c–j; Table 4; see also Ostrom, 1966; Baszio, 1997b; Dodson et al., 2004). The buccal surface of the tooth is weakly convex while the lingual surface is largely flat (with the exception of the primary ridge), giving the crown an overall ‘parlinon’ cross-section (sensu Hendrickx et al., 2015). Mesial teeth have swollen cingula that lack a distinct morphology; meanwhile, distal teeth possess a V-shaped cingulum that is present on either side of the primary ridge and continues apically up the mesial and distal margins of the lingual surface to the broadest mesiodistal extent of the tooth (Ryan et al., 2012). This contrasts with the cingula present in ankylosaur, thescelosaurid, and pachycephalosaurid teeth, which are restricted to the base of the crown (c.f., Fig. 3; Table 4; Data S1; see also Baszio, 1997b; Hudgins et al., 2022). Ceratopsids possess a similar cingulum morphology, but the cingula are more U-shaped than V-shaped (c.f., Fig. 4c–j; Table 4; Data S1; see also Baszio, 1997b; Dodson et al., 2004). Basal to the cingulum is a sharp neck constriction leading into a single straight root. Ceratopsids, by contrast, lack a neck constriction and possess bifurcating roots (Fig. 4c–j; Table 4; see also Ostrom, 1966; Baszio, 1997b; Dodson et al., 2004). Ryan et al. (2012) provide further insight into the dental anatomy of *U. koppelhusae* and interspecific variation in leptoceratopsid dental morphology.

Two dental morphotypes are present in *Unescoceratops koppelhusae*. The mesial morphotype is more bulbous in appearance, largely owing to a swollen apicobasal ridge and cingulum, and possesses an ‘irregular’ enamel texture (sensu Hendricx et al., 2015). Only the mesialmost tooth of TMP 1995.012.0006 belongs to this morphotype (Fig. 4a). The distal morphotype is comparatively broad and buccolingually compressed, so that the ridges and cingulum on the lingual surface of the crown stand out in sharp relief (Fig. 4b). The enamel on the distal teeth has a ‘veined’ texture on the lingual surface (sensu Hendrickx et al., 2015).

#### 3.1.6 *Centrosaurus apertus* (Ceratopsidae, Centrosaurinae)

The maxillary teeth of *Centrosaurus apertus* are large and arcuate, as is standard for ceratopsids (Fig. 4c–e; Table 4; see also Ostrom, 1966; Baszio, 1997b; Dodson et al., 2004; Mallon & Anderson, 2014b). The crown is mesiodistally broadest at the base and slopes gently into a blunt apex, with average CH, CBL, and CA values of 14.7 mm, 13.0 mm, and 52°, respectively. The maxillary crowns possess lingually curved apices, and only the buccal surface in enameled. The crown is bisected by a gracile, distally offset ‘primary’ (apicobasal) ridge (Ostrom, 1966; Baszio, 1997b; Dodson et al., 2004; Mallon & Anderson, 2014b), which differs from the prominent, more central primary ridge observed in *Chasmosaurus russelli* (c.f., Fig. 4h– j; Table 4). The mesial carina bears 4-8 fine denticles, while the distal carina bears 4-6. Each denticle has associated ridges on both the buccal and lingual surfaces of the crown. In *Ch. russelli*, by contrast, denticles are absent and crown ornamentation is limited to the lingual side (c.f., Fig. 4h–j; Table 4). *Centrosaurus apertus* teeth lack constricted necks. In *Ce. apertus*, the cingulum makes a U-shape that leads into prominent apicobasal ridges along both the mesial and distal margins of the crown, which are here termed ‘lateral ridges.’ Only the buccal surface of the crown is enameled. The enamel has a smooth texture over most of the crown surface but features small crenulations on the lateral ridges.

*Centrosaurus apertus* displays a high degree of pseudoheterodonty in the maxilla. Three general morphotypes were identified based on the mesial-distal positions of the teeth, although the teeth form a gradient and a given tooth may combine features from multiple morphotypes. The mesial morphotype is small and arcuate in profile, with a pronounced primary ridge and comparatively small lateral ridges (Fig. 4c). The mesial teeth show little wear compared to the more distal teeth. This morphotype is similar to the mesial teeth of *Chasmosaurus russelli* (c.f., Fig. 4h). The intermediate maxillary morphotype of *Ce. apertus* is large and arcuate (Fig. 4d). The intermediate teeth often show considerable apico-lingual wear on the lingual surface, which somewhat obscures the ridges associated with the denticles on the lingual surface. The lateral ridges remain relatively small in the intermediate morphotype, and the primary ridge is less prominent than in the mesial morphotype. The distal morphotype is similar overall to the intermediate morphotype, but it shows less wear apicobasal wear on the lingual surface and more prominent lateral ridges (Fig. 4e).

The dentary teeth of *Centrosaurus apertus* are similar to their maxillary counterparts in their overall arcuate morphology (Fig. 4f, g), and they have a mean CH, CBL, and CA values of 16.3 mm, 16.6 mm, and 49°. In contrast to the maxillary teeth from *Ce. apertus*, the dentary teeth possess pointed, buccally curved apices, and only the lingual surface is enameled (Table 4). The primary and lateral ridges on the dentary teeth are substantially more prominent and mesiodistally thick than they are on the maxillary teeth (c.f., Fig. 4c–e). The mesial carina bears 4-6 fine denticles, while the number of denticles on the distal carina is obscured due to wear affecting the entire dentary tooth row of the specimen examined. The denticles on the mesial carina are associated with short ridges. The dentary arcade lacks the distinct morphotypes noted in the maxilla; however, the distal teeth tend to be progressively larger and more worn (Fig. 4g) than their mesial counterparts (Fig. 4f).

#### 3.1.7 *Chasmosaurus russelli* (Ceratopsidae, Chasmosaurinae)

The maxillary teeth of *Chasmosaurus russelli* are typical for the Ceratopsidae, being broad and arcuate (Fig. 4h–j; Table 4; see also Ostrom, 1966; Baszio, 1997b; Dodson et al., 2004; Mallon & Anderson, 2014b). They are broadest near the base and slope evenly towards a sharp apex, with average CH, CBL, and CA values of 18.1 mm, 14.6 mm, and 43°, respectively. This contrasts with *Centrosaurus apertus* maxillary teeth, which rise to a comparatively blunt apex (c.f., Fig. 4c–e; Table 4), although heavily worn teeth on *Ch. russelli* UALVP 40 share this blunt appearance. The apex of the crown is lingually curved. The buccal surface is bisected by a robust, slightly offset primary ridge (Ostrom, 1966; Baszio, 1997b; Dodson et al., 2004; Mallon & Anderson, 2014b), in contrast with the fine, substantially offset primary ridge observed on maxillary teeth of *Ce. apertus* (c.f., Fig. 4c–e; Table 4). Denticles and associated ridges are absent from both TMP 1981.019.0175 and UALVP 40, although short crenulations extend basally from the carina on the lingual surface of the crown. No neck constriction is present, but a cingulum marks the boundary between the roots and the crown and forms lateral ridges that follow the margins of the tooth until they start to converge on the apex. The lateral ridges are less prominent than those of *Ce. apertus* and lack crenulations (c.f., Fig. 4c–f; Table 4). The enamel generally has a smooth texture across the buccal surface of the crown, and the lingual surface is unenameled.

The maxillary teeth of *Chasmosaurus russelli* are pseudoheterodont, as with the maxillary teeth of *Centrosaurus apertus*. While the dentition displays a morphological gradient along the arcade, three general morphotypes were identified. The mesial morphotype is small and arcuate in profile (Fig. 4h). The mesial teeth are also relatively unworn and exhibits small primary ridges and comparatively prominent lateral ridges. The mesial maxillary teeth thus resemble their counterparts in *Ce. apertus* (c.f., Fig. 4c). The intermediate morphotype is substantially larger and has a more triangular profile, with large primary ridges and reduced lateral ridges (Fig. 4i). The lingual surface of the intermediate teeth is dominated by large wear facets, typical of derived ceratopsids (Ostrom, 1966; Mallon & Anderson, 2014b), but these wear facets are more apicobasally sheer than those of *Ce. apertus*. The distal maxillary morphotype in *Ch. russelli* is moderately sized and more triangular than the mesial and intermediate morphotypes (Fig. 4j). The buccal surface possesses a pronounced primary ridge and very weakly developed apicobasal ridges, although these ridges are not associated with denticles as in *U. koppelhusae* (c.f., Fig. 4b; Table 4). The lingual surfaces of these teeth are relatively unworn but tend to lack the distinct crenulations seen on the lingual surfaces of the mesial teeth.

### 3.2 Morphometric results

#### 3.2.1 Ceratopsids included

At a coarse taxonomic resolution, the first two canonical variates explain 98.36% of the morphological variation among taxa (CV1 = 92.94%, CV2 = 5.42%; Table 5). M-CL and MCL have major negative loadings on CV1, while AL and MDL have minor positive loadings and NL and DDH have minor negative loadings (Fig. 5a; Table S2). AL, DCL, MDH, MDL, and CH have major positive loadings on CV2, while MCL and DDL have major negative loadings and M-CL has a minor positive loading (Fig. 5a; Table S2). Graphically, the Ankylosauria and Leptoceratopsidae form two broad, slightly overlapping clusters in the second and third quadrants of the ordination (Fig. 5b). Meanwhile the Pachycephalosauridae and Ceratopsidae form two denser, substantially overlapping clusters extending from the origin into the first and fourth quadrants (Fig. 5b). The thescelosaurid datapoint is isolated along the CV1 axis from the clusters representing the other taxa (Fig. 5b). The confusion matrix successfully classified 84.4% of the teeth. A one-way omnibus PERMANOVA found significant separation in tooth morphologies among taxa (*F*_3,85_ = 3.78, *α* = 0.05, *p* < 0.001; Table 6), and a post hoc pairwise PERMANOVA revealed statistically significant separation between every combination of the four families (*α* = 0.05; Table 7).

**TABLE 5.** Proportions of trace for CVA based on 10 linear measurements of ornithischian teeth, including ceratopsids, at coarse and fine levels of taxonomic resolution.

| **Resolution** | **CV1** | **CV2** | **CV3** | **CV4** | **CV5** | **CV6** |
|---|---|---|---|---|---|---|
| Coarse | 0.9294 | 0.0542 | 0.0147 | 0.0018 |  |  |
| Fine | 0.7251 | 0.2497 | 0.0140 | 0.0070 | 0.0037 | 0.0004 |

**FIGURE 5.**
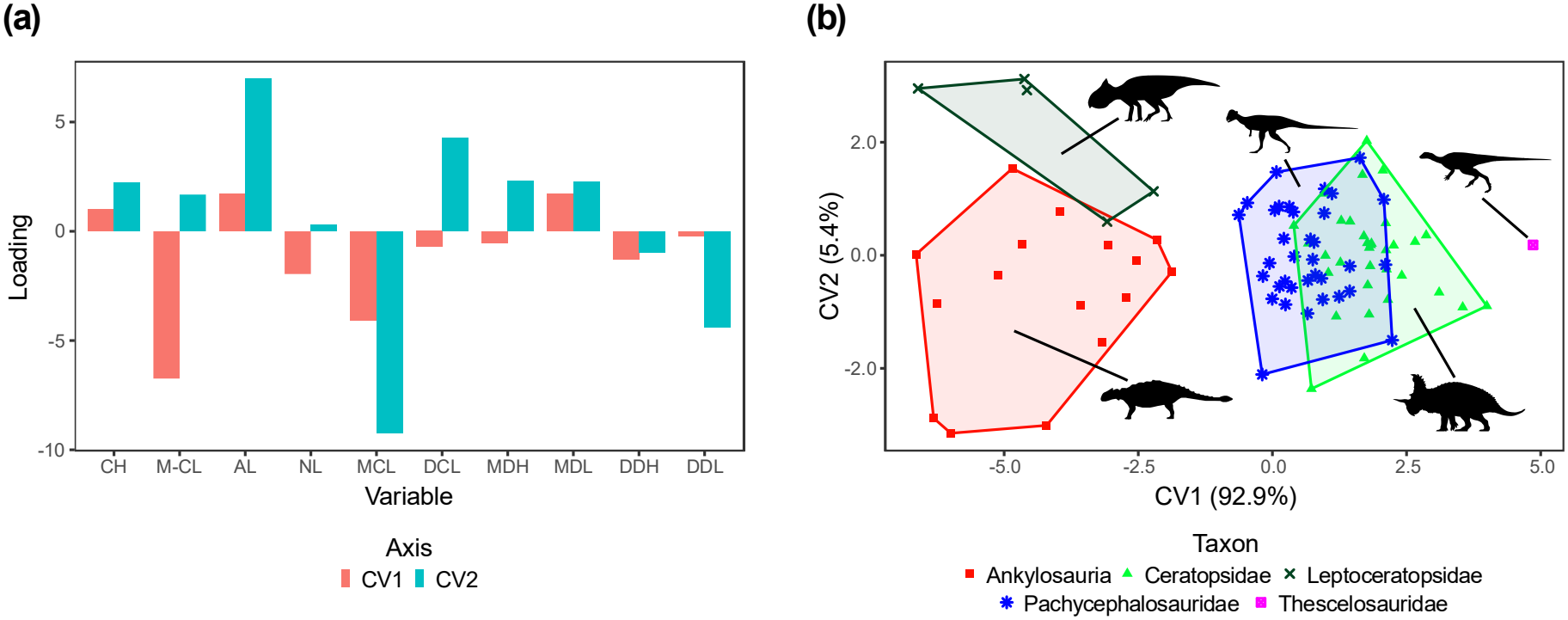
Canonical variates analysis output for 10 linear morphometric measurements of ornithischian teeth at a coarse taxonomic level. The first two axes collectively explain over 98% of the morphological variation among ornithischian teeth (Table 5). Loadings plot showing the relative contributions of the individual linear measurements to the first two canonical variates (a). The numerical loadings of all axes, including those not shown here, are presented in Table S2. Ordination showing the distribution of different teeth, separated by taxon, in morphospace (b). Silhouettes were acquired from PhyloPic (https://www.phylopic.org/); sources for individual silhouettes are listed in Table S11.

**TABLE 6.**
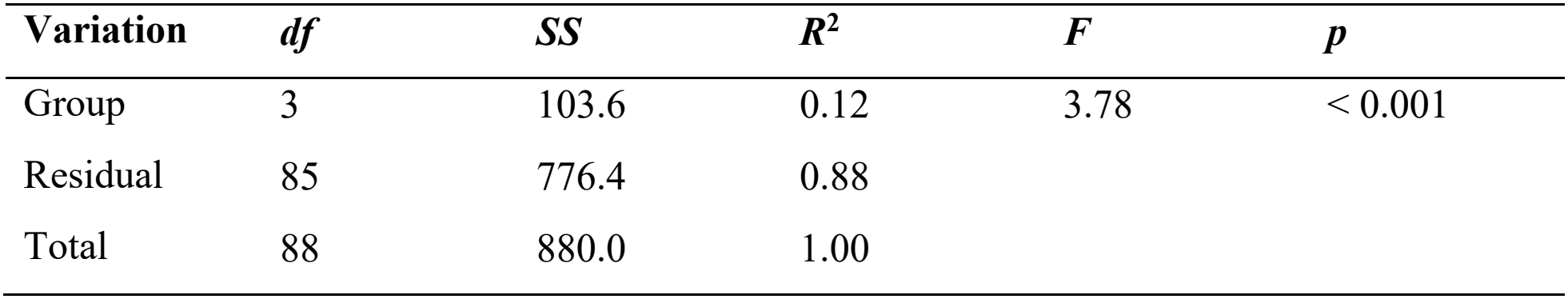
Omnibus PERMANOVA run using the Mahalanobis distance measure over 10,000 iterations and 10 linear measurements of ornithischian teeth classified at a coarse taxonomic resolution. Ceratopsidae was included in the analysis, but Thescelosauridae was excluded based on low specimen count (*n* = 1).

| **Variation** | ***df*** | ***SS*** | ***R*<sup>2</sup>** | ***F*** | ***p*** |
|---|---|---|---|---|---|
| Group | 3 | 103.6 | 0.12 | 3.78 | < 0.001 |
| Residual | 85 | 776.4 | 0.88 |  |  |
| Total | 88 | 880.0 | 1.00 |  |  |

**TABLE 7.** Post hoc pairwise PERMANOVA based on results of coarse resolution omnibus PERMANOVA with ceratopsids included (Table 6).

| **Comparison** | ***F*** | ***R*<sup>2</sup>** | ***p*** | **Holm-adjusted *p*** |
|---|---|---|---|---|
| Ankylosauria/Ceratopsidae | 4.57 | 0.09 | 0.001 | 0.006 |
| Ankylosauria/Leptoceratopsidae | 1.88 | 0.09 | 0.002 | 0.006 |
| Ankylosauria/Pachycephalosauridae | 4.93 | 0.09 | 0.001 | 0.006 |
| Ceratopsidae/Leptoceratopsidae | 3.42 | 0.09 | 0.001 | 0.006 |
| Ceratopsidae/Pachycephalosauridae | 3.48 | 0.05 | 0.001 | 0.006 |
| Leptoceratopsidae/Pachycephalosauridae | 3.53 | 0.09 | 0.001 | 0.006 |

At a fine taxonomic resolution, the first two canonical variates explain 97.48% of the morphological variation among taxa (CV1 = 72.51%, CV2 = 24.97%; Table 5). M-CL and DDL have major negative loadings on CV1, while CH has a major negative loading and NL and MCL have minor positive loadings (Fig. 6a; Table S3). Meanwhile, CH, M-CL, NL and MCL have major negative loadings for CV2, while AL has a major positive loading and MDL has a minor positive loading (Fig. 6a; Table S3). Graphically, the Ankylosauridae, Nodosauridae, and Leptoceratopsidae form sparse, moderately sized clouds in the fourth quadrant (Fig. 6b). The Pachycephalosauridae form a denser, moderately large cloud near the origin and overlap significantly in morphology with the Centrosaurinae, which form a large cloud that extends from the origin into the first and second quadrants. The Chasmosaurinae form a tight, substantially offset cloud in the third quadrant, and the orodromine datapoint is isolated in the second quadrant. The confusion matrix correctly classified 93.3% of the teeth. A one-way omnibus PERMANOVA found statistically significant separation in tooth morphologies among taxa (*F*_5,83_ = 4.91, *α* = 0.05, *p* < 0.001; Table 8), and a post hoc pairwise PERMANOVA revealed statistically significant separation between most combinations of taxa, with the exceptions of the pairings between Ankylosauridae and Nodosauridae; Ankylosauridae and Chasmosaurinae; Ankylosauridae and Leptoceratopsidae; Nodosauridae and Leptoceratopsidae; and Chasmosaurinae and Leptoceratopsidae (*α* = 0.05; Table 9). This was likely owing to the small sample size of teeth available for morphometric analysis for Ankylosauridae (*n* = 5), Leptoceratopsidae (*n* = 5), and Chasmosaurinae (*n =* 6) compared to other taxa included in this study (Table 2).

**FIGURE 6.**
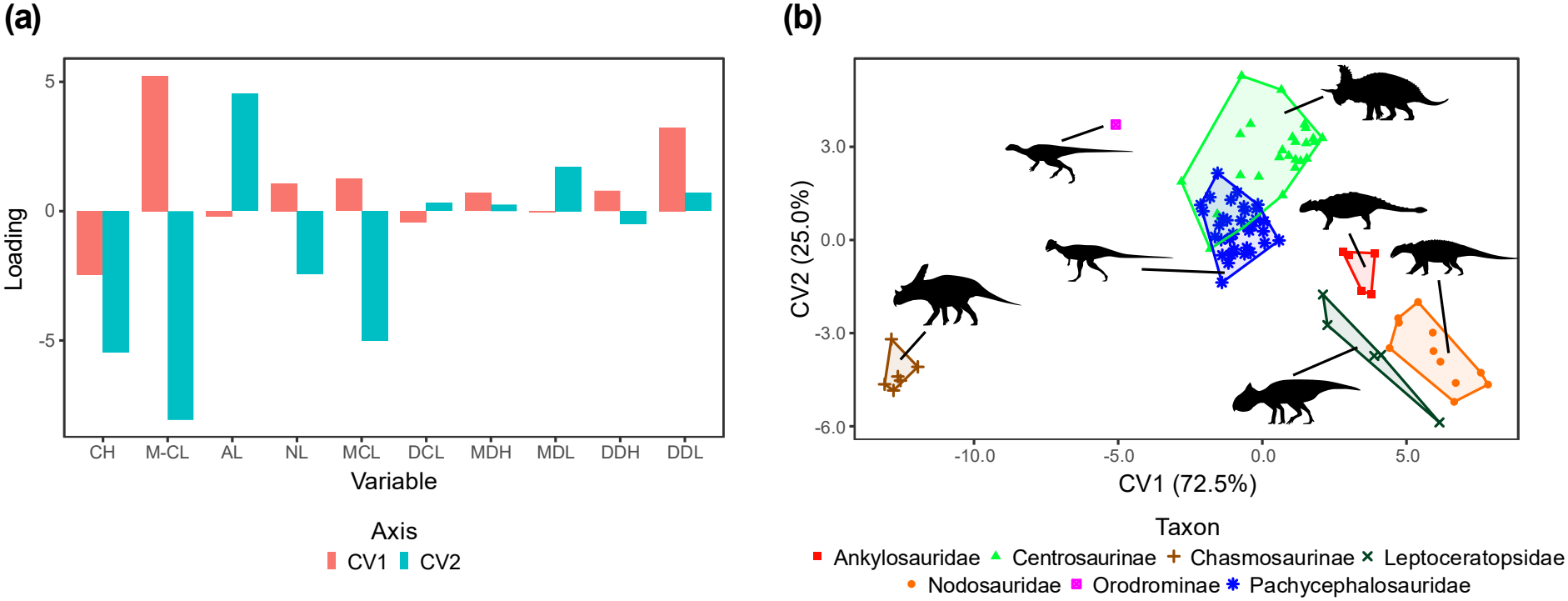
Canonical variates analysis output for 10 linear morphometric measurements of ornithischian teeth at a fine taxonomic level. The first two axes collectively explain over 97% of the morphological variation among ornithischian teeth (Table 5). Loadings plot showing the relative contributions of the individual linear measurements to the first two canonical variates (a). The numerical loadings of all axes, including those not shown here, are presented in Table S3. Ordination showing the distribution of different teeth, separated by taxon, in morphospace (b). Silhouettes were acquired from PhyloPic (https://www.phylopic.org/); sources for individual silhouettes are listed in Table S11.

**TABLE 8.** Omnibus PERMANOVA run using the Mahalanobis distance measure over 10,000 iterations and 10 linear measurements of ornithischian teeth classified at a fine taxonomic resolution. Centrosaurinae and Chasmosaurinae were included in the analysis, but Orodrominae was excluded based on low specimen count (*n* = 1).

| **Variation** | ***df*** | ***SS*** | ***R*<sup>2</sup>** | ***F*** | ***p*** |
|---|---|---|---|---|---|
| Group | 5 | 200.9 | 0.23 | 4.91 | < 0.001 |
| Residual | 83 | 679.1 | 0.77 |  |  |
| Total | 88 | 880.0 | 1.00 |  |  |

**TABLE 9.** Post hoc pairwise PERMANOVA based on results of fine resolution omnibus PERMANOVA with ceratopsids included (Table 8).

| **Comparison** | ***F*** | ***R*<sup>2</sup>** | ***p*** | **Holm-adjusted *p*** |
|---|---|---|---|---|
| Ankylosauridae/Nodosauridae | 1.39 | 0.09 | 0.046 | 0.184 |
| Ankylosauridae/Centrosaurinae | 2.86 | 0.09 | 0.001 | 0.015 |
| Ankylosauridae/Chasmosaurinae | 1.00 | 0.10 | 1.000 | 1.000 |
| Ankylosauridae/Leptoceratopsidae | 1.00 | 0.11 | 1.000 | 1.000 |
| Ankylosauridae/Pachycephalosauridae | 3.83 | 0.09 | 0.001 | 0.015 |
| Nodosauridae/Centrosaurinae | 3.74 | 0.09 | 0.001 | 0.015 |
| Nodosauridae/Chasmosaurinae | 1.66 | 0.10 | 0.002 | 0.015 |
| Nodosauridae/Leptoceratopsidae | 1.44 | 0.09 | 0.036 | 0.180 |
| Nodosauridae/Pachycephalosauridae | 4.68 | 0.10 | 0.001 | 0.015 |
| Centrosaurinae/Chasmosaurinae | 3.3 | 0.10 | 0.001 | 0.015 |
| Centrosaurinae/Leptoceratopsidae | 2.89 | 0.09 | 0.001 | 0.015 |
| Centrosaurinae/Pachycephalosauridae | 3.86 | 0.06 | 0.001 | 0.015 |
| Chasmosaurinae/Leptoceratopsidae | 1.00 | 0.10 | 1.000 | 1.000 |
| Chasmosaurinae/Pachycephalosauridae | 4.32 | 0.10 | 0.001 | 0.015 |
| Leptoceratopsidae/Pachycephalosauridae | 3.53 | 0.09 | 0.001 | 0.015 |

#### 3.2.2 Ceratopsids excluded

When ceratopsids are excluded from the dataset, the level of separation in tooth morphologies among taxonomic groups declines substantially. At a coarse taxonomic resolution, the first two canonical variates explain approximately 98.11% of the morphological variation among taxa (CV1 = 87.37%, CV2 = 10.74%; Table S4). MCL and DDL have major negative loadings on CV1 (Fig. S1a; Table S5). CH, M-CL, and AL have moderate positive loadings, and NL has a moderate negative loading. Meanwhile, M-CL has a major negative loading on CV2, and NL has a major positive loading (Fig. S1a; Table S5). Graphically, the teeth form an overlapping gradient on the CV1 axis, with ankylosaurs forming a large, sparse cloud in the negative portion of CV1 and the thescelosaurid datapoint falling near cloud (Fig. S1b). Pachycephalosaurs form a large, somewhat dense cloud that occupies the centre of the plot, while leptoceratopsids form a wide cloud that occupies the right side of the plot (Fig. S1b). One leptoceratopsid tooth overlaps with the pachycephalosaur cloud. On the CV2 axis, all of the taxa overlap substantially. The confusion matrix correctly classified 89.5% of the teeth. A one-way omnibus PERMANOVA found statistically significant separation among taxa (*F*_2,53_ = 2.49, *α* = 0.05, *p* < 0.001; Table S6), and a post hoc pairwise PERMANOVA found significant separation among all combinations of the taxa included in this test (*α* = 0.05; Table S7).

When the data are analysed at a fine taxonomic resolution with ceratopsids excluded, the first two canonical variates explain 91.24% of the morphological variation among taxa (CV1 = 75.08%, CV2 = 16.16%; Table S4). MCL and DDL have major negative loadings on CV1, while AL and NL have moderate positive and negative loadings, respectively (Fig. S2a; Table S8). Meanwhile, CH and NL have a major positive loading on CV2, and AL has a major negative loading (Fig. S2a; Table S8). Graphically, the distribution of teeth on the ordination are similar to that of the coarse-resolution analysis excluding ceratopsids (c.f., Fig. S1b). The taxa form an overlapping gradient along CV1, with ankylosaurids, nodosaurids, and the orodromine occupying the left portion of the plot; pachycephalosaurids occupying the central portion; and leptoceratopsids forming a broad cloud on the right portion of the plot with little overlap with pachycephalosaurids (Fig. S2b). Along the CV2 axis, ankylosaurids and nodosaurids are largely separated, but both taxa overlap with pachycephalosaurids and leptoceratopsids. The confusion matrix correctly classified 89.5% of the teeth. A one-way omnibus PERMANOVA found statistically significant separation among taxa (*F*_3,52_ = 2.32, *α* = 0.05, *p* < 0.001; Table S9), and a post hoc pairwise PERMANOVA identified statistically significant separation between ankylosaurids and pachycephalosaurids; nodosaurids and pachycephalosaurids; and leptoceratopsids and pachycephalosaurids (*α* = 0.05; Table S10).

## 4 DISCUSSION

The results indicate that teeth of *Anodontosaurus inceptus*, *Edmontonia rugosidens*, *Stegoceras validum*, *Unescoceratops koppelhusae*, *Centrosaurus apertus*, and *Chasmosaurus russelli* (Table 1), and of the ‘Dinosaur Park orodromine’ (Brown et al., 2013b), can be distinguished from one another using a combination of qualitative analysis and quantitative morphometrics. Provided that these specimens are representative of the higher taxa to which they belong, the data indicate that it may be possible to identify isolated ornithischian teeth from the DPF more precisely than previously recognized in either comparative studies (e.g., Sereno, 1986; Baszio, 1997b) or reports on vertebrate microfossil assemblages (e.g., Peng et al., 2001; Fanti & Miyashita, 2009; Amiot et al., 2010). CVA provided good separation when ceratopsids were included and taxonomic resolution was coarse, with overlap limited to ceratopsids and pachycephalosaurids, and a confusion matrix was able to correctly classify 84.4% of the teeth. CVA provided even better separation with ceratopsids included and taxonomic resolution fine, with minor overlap limited to the pachycephalosaurids and centrosaurines, and a confusion matrix able to correctly classify 93.3% of the teeth.

Although these results might seem counter-intuitive, the better separation observed at a fine taxonomic resolution likely had to do with the quantitative mechanics of CVA. Unlike most ordination methods, such as principal components analysis (PCA), CVA accounts for *a priori* group assignment when plotting teeth in morphospace (Hammer & Harper, 2024); thus, CVA partitions morphological variation into within-group and among-groups variation. At a coarse taxonomic resolution, morphological variation among the taxa recognized at the finer scale is subsumed into within-group variation, resulting in a higher error term; at a fine taxonomic resolution, by contrast, morphological variation among the fine-scale taxa is among-groups variation by definition, resulting in better morphometric separation among groups. These results are echoed by those of the omnibus PERMANOVAs, which partitioned morphological variation similarly (Hammer & Harper, 2024). Although both tests gave significant results, the error term was larger for the coarse taxonomic resolution PERMANOVA (Table 6) than for the fine taxonomic resolution one (Table 8), indicating that the latter approach partitioned morphological variation more effectively.

CVA performed worse when ceratopsid teeth were excluded from the dataset, regardless of the taxonomic resolution of the analysis. Although both analyses without ceratopsid teeth returned confusion matrices that correctly identified 89.5% of the teeth, there was a lot more overlap on the plots than was the case for the analyses that included ceratopsid teeth. Likewise, both analyses without ceratopsid teeth returned significant omnibus PERMANOVA values, but yielded fewer significant pairwise results than the analyses with ceratopsid teeth. This suggests that inclusion of ceratopsid teeth helped the analysis identify variables that proved useful in discriminating non-ceratopsid teeth. At coarse taxonomic resolution, for example, M-CL had a substantial negative loading on CV1 with ceratopsids included (Fig. 5), while it had a smaller positive loading on CV1 when ceratopsids were excluded from the dataset (Fig. S1). In the first instance, M-CL was likely emphasized in the ordination because ceratopsid teeth, which constituted a substantial portion of the dataset, are broadest near the midpoint off the crown. This measurement also proves useful in distinguishing pachycephalosaurid teeth, which are also broadest near the midpoint of the crown, from those of ankylosaurs and leptoceratopsids.

However, when ceratopsids are removed from the dataset, the relative morphometric contributions of the different taxa changes, causing M-CL to be deprioritized in the ordination. This, in turn, results in a greater degree of overlap between pachycehpalosaurids, ankylosaurids, and leptoceratopsids. Thus, our morphometric findings indicate that ornithischian teeth from the DPF can be accurately identified to a fine taxonomic resolution, especially if ceratopsid teeth are included in the dataset. Qualitative analysis also revealed diagnostic morphological features that could be used in conjunction with morphometrics to assign isolated ornithischian teeth to either coarse or fine taxonomic groupings (Table 4).

### 4.1 Identifying isolated ornithischian teeth in the DPF

Using a combination of discrete morphological traits and morphometric analysis, it is possible to identify isolated non-hadrosaurid ornithischian teeth to a finer taxonomic resolution than previously recognized in the DPF. Although ceratopsids have leaf-shaped teeth superficially resembling those of other non-hadrosaurid ornithischians, their teeth can be easily discriminated from other ornithischians based on their large overall size and arcuate morphology (as opposed to the foliodont morphology seen in many ornithischians). Ceratopsid teeth are also unique for lacking enamel on their occlusal surface and for possessing prominent primary and lateral ridges on the anti-occlusal surface (i.e., the buccal surface on maxillary teeth and lingual surface on dentary teeth; see also Ostrom, 1966; Sereno, 1986; Baszio, 1997b; Dodson et al., 2004; Mallon and Anderson, 2014b). When the roots are present, ceratopsid teeth can be further distinguished from those of other ornithischian taxa by the lack of a distinct neck constriction and a buccolingually bifurcated root (Ostrom, 1966; Dodson et al., 2004; Mallon and Anderson, 2014b).

Relatively few detailed descriptions of ceratopsid teeth have been published in the literature, but it is widely understood that dental morphology is highly conservative within Ceratopsidae (Hatcher et al., 1907; Ostrom, 1966; Tyson, 1977; Baszio, 1997b; Dodson et al., 2004; Currie et al., 2008; Mallon and Anderson, 2014b). Despite this, the present study was able to identify three main differences in tooth morphology between the centrosaurine *Ce. apertus* and the chasmosaurine *Ch. russelli*. First, centrosaurine teeth tend to be relatively low (CH = 14.7 mm) and have rounded carina that lead into a blunt apex, creating an arcuate profile; meanwhile, chasmosaurine teeth tend to be taller (CH = 18.1 mm) and have straighter carina that lead into a pointed apex, resulting in a triangular outline. Second, the primary ridges on *Ce. apertus* teeth are shallow and gracile, while those on *Ch. russelli* teeth are much larger and more robust. Third, the maxillary teeth of *Ce. apertus* possess small, albeit distinct, denticles with short associated ridges on the buccal and lingual surface, while the maxillary teeth of *Ch. russelli* lack denticles altogether. It is possible that the denticles were simply worn off the two specimens of *Ch. russelli* described in this study, although the macrowear patterns on the lingual surface of the maxillary teeth of TMP 1981.019.0175 are not consistent with this hypothesis. The clear separation between centrosaurine and chasmosaurine teeth in morphospace suggest that morphometrics can be an additional tool to help separate teeth from the two subfamilies. Taken together, these results indicate that ceratopsid teeth are more morphologically variable than previously recognized; future research should document and analyze morphological differences in ceratopsid teeth to determine whether the differences noted above are unique to the taxa included in this study or can be generalized to other ecosystems.

Leptoceratopsids are unique among ornithischian taxa in the DPF with foliodont teeth: the dentary teeth have mesially offset prominent primary ridges the asymmetrically bisect their anti-occlusal (i.e., lingual) surface, and they possess secondary ridges that are only associated with two of the 4–9 denticles on the distal carina. Unlike most ornithischian teeth, which possess a cingulum that is restricted to the base of the tooth, the cingulum on leptoceratopsid teeth follows the margin of the tooth until mesiodistally broadest length of the crown, creating a V-shape. This is similar to the U-shaped cingulum noted in ceratopsid teeth; however, the leptoceratopsid cingulum does not form distinct lateral ridges that run parallel to the primary ridge. The small degree of overlap in the CVA ordinations and inability of the PERMANOVA to distinguish leptoceratopsid teeth from ankylosaurid, nodosaurid, and chasmosaurine teeth suggest that morphometric results should be interpreted cautiously and in conjunction with qualitative morphological characteristics. Further, there are two important caveats that must be considered with this assessment of leptoceratopsid dental morphology. First, the mesial dentary tooth morphotype described herein lacks many of the features that distinguish leptoceratopsid teeth from those of different ornithischians. Given that only one *U. koppelhusae* tooth belongs to this morphotype, it is impossible to assess whether this morphotype consistently possesses different features that helps distinguish it from other ornithischian teeth. Second, no maxillae with teeth preserved in-situ have been described for *U. koppelhusae* (Ryan & Currie, 1998; Ryan et al., 2012). Some basal ceratopsians are known for having distinct tooth morphotypes in their maxilla and dentary (Tanoue et al., 2009), so it is possible that *U. koppelhusae* may have additional dental morphotypes that cannot be described with current material.

Ankylosaur teeth possess a largely plesiomorphic foliodont morphology that superficially resembles those of pachycephalosaurs and orodromines; however, a few features can distinguish ankylosaur teeth from those of other ornithischians. Ankylosaur teeth possess pronounced cingula on at least one side of their crown, whereas the cingula on pachycephalosaurids and orodromines, when present, are typified by weak basal swellings. Ankylosaur teeth also tend to possess larger denticles with more pronounced associated ridges than other ornithischian taxa, which corresponds to a lower density of denticles on their carinae.

The morphological differences between ankylosaurid and nodosaurid teeth have long been noted in the literature (Coombs, 1978, 1990; Vickaryous et al., 2004; Mallon & Anderson, 2014b; Cross et al., 2025), which are generally supported by the results of this study. The distal morphotype of nodosaurid teeth are uniquely tall and narrow (CH = 10.6 mm, CBL = 10.8 mm) and can thus be readily distinguished from other ornithischian taxa included in this study based on size. However, the mesial morphotype of nodosaurid teeth are comparatively short and wide (CH = 6.8 mm, CBL = 7.9 mm) and overlap considerably with those of ankylosaurids (CH = 5.1 mm, CBL = 6.6 mm), making it more difficult to identify to the family level (see also Cross et al., 2025). Cingulum morphology can also be a useful feature when identifying ankylosaur teeth: both mesial and distal morphotypes of nodosaurid teeth have pronounced cingula that circumscribe the base of the crown, while the cingulum of ankylosaurid teeth is poorly defined on the buccal surface and split into two distinct lobes on the lingual surface. The teeth can be further differentiated based on denticle morphology. Both morphotypes of nodosaurid teeth have few large denticles and deep associated ridges that terminate near the cingulum; in contrast, ankylosaurid teeth have a greater number of small denticles with shorter associated ridges. Ankylosaurids and nodosaurids plotted separately on both fine taxonomic resolution CVA ordinations; however, PERMANOVA did not identify statistically significant differences in tooth morphology between the two families. These quantitative results suggest linear morphometrics should be used cautiously and interpreted with the support of qualitative morphological features (see also Cross et al., 2025). Furthermore, a recent analysis by Cross et al. (2025) suggested that the qualitative and morphometric features discussed herein are highly variable within Ankylosauridae and Nodosauridae, indicating these features may not be useful for distinguishing isolated ankylosaur teeth outside of the DPF.

Teeth from the “Dinosaur Park orodromine” and *Stegoceras validum* have been described in great detail (Baszio, 1997b; Brown et al., 2013b; Hudgins et al., 2022), and teeth from thescelosaurids and pachycephalosaurids have been more generally compared (Hudgins et al., 2022). Although teeth from the Dinosaur Park orodromine are similar to those of pachycephalosaurids, they have a distinct carina morphology. Both the segmented orodromine tooth described in this study and the isolated orodromine teeth described by Brown et al. (2013b) possess straight mesial carinae and lingually deflected distal carinae, so the two together appear to form a sigmoidal line in apical view (Data S1; see also Brown et al., 2013:fig. 11). In contrast, the mesial and distal carinae are both straight in pachycephalosaurids (Baszio, 1997b; Hudgins et al., 2022). Additionally, the orodromine tooth described in this paper is smaller and proportionately narrower (CH = 2.2 mm, CBL = 2.4 mm) than the those of the pachycephalosaurids (CH = 4.2 mm, CBL = 4.7 mm). The orodromine tooth also showed good separation from pachycephalosaurid teeth when plotted on each CVA ordination; however, the single representative datapoint for the orodromine tooth prevents any definitive statements on the taxonomic utility of morphometrics for this taxon.

### 4.2 Community palaeoecology

The Dinosaur Park Formation is well-known for its extensive ornithischian faunas, represented by isolated bones, associated skeletons, and bonebed samples, as well as in vertebrate microfossil assemblages (Béland & Russell, 1978; Brinkman, 1990; Eberth, 1990; Baszio, 1997a; Brinkman et al., 1998; Brinkman et al., 2005; Ryan & Evans, 2005; O’Gorman & Hone, 2012; Brown et al., 2013a, b). Body fossils of small-bodied ornithischians (i.e., leptoceratopsids, pachycephalosaurids, and thescelosaurids) are scarce in the formation, while those of large-bodied ornithischians (i.e. ankylosaurids, ceratopsids, and hadrosaurids) are comparatively more abundant. This bias towards large-bodied macrofossils in the DPF also affects theropods (Currie, 2005b; Longrich & Currie, 2009). An apparent bias towards large-bodied dinosaurs has also been observed in many other formations from the Late Cretaceous of Laramidia, such as the Milk River, Hell Creek, Horseshoe Canyon, Scollard, Lance, and Foremost Formations (Baszio, 1997a; Brown et al., 2021). This observation is at odds with our knowledge of modern ecosystem dynamics, wherein small-bodied animals tend to numerically dominate their respective clades (Maurer et al., 1992; Blackburn & Gaston, 1994, 1998; Kozłowski & Gawelczyk, 2002).

Taphonomy has been proposed as one explanation for this apparent dissonance between Cretaceous and modern vertebrate communities: small animals have fragile skeletons that are more likely to be destroyed, rather than buried, in reasonably high-energy fluvial systems such as those found in Laramidia (Brown et al., 2013a, b, 2021). Brown et al. (2013a) demonstrated that size was a significant factor in vertebrate body fossil preservation in the DPF. As a result, dinosaurs with a mass below 60 kg are often represented by fragmentary or isolated elements, while those with a mass greater than 370 kg tend to be relatively complete. While this systemic taphonomic bias should affect every taxon during its juvenile stages, it may also explain the apparent lack of mature small-bodied taxa. However, O’Gorman & Hone (2012) argued that Laramidian dinosaur faunas were genuinely predisposed towards gigantism. Assuming dinosaurs had a body mass distribution similar to modern mammals, they calculated that a taphonomic bias against dinosaurs with a mass below 60 kg would result in 99.99% of dinosaur biodiversity being hitherto lost or undescribed. Thus, even if taphonomic bias somewhat affected the size distribution of dinosaurs, they concluded it did not do so in a meaningful way (O’Gorman & Hone, 2012).

Vertebrate microfossil localities may provide insight into this debate as they tend to preserve elements that are present in many taxa, such as fish scales or vertebrate teeth (Brinkman, 1990; Eberth, 1990; Brinkman et al., 2004; Brinkman et al., 2005; Rogers & Brady, 2010; Gilbert et al., 2018). While microsites are not without their own biases and should not be taken as an entirely representative reconstruction of their respective palaeocommunities, they may be less prone to taphonomic size biases than other types of fossil-bearing deposit in alluvial setting such as the DPF. Numerous microsite studies have been conducted on the DPF to date, and most continue to recover great abundances of hadrosaurid material (Brinkman, 1990; Baszio, 1997a; Brinkman et al., 2005; Gilbert et al., 2018). This may partially reflect high tooth replacement rates in hadrosaurids (Erickson, 1996), although microsite material can also include non-dental elements. Ceratopsid abundance is highly variable across studies (Brinkman, 1990; Baszio, 1997a; Brinkman et al., 2005; Gilbert et al., 2018). Ankylosaurs are often extremely abundant, while small-bodied ornithischians, if reported at all, are scarce. In contrast, microsite studies tend to report higher ratios of small-bodied to large-bodied theropods that are more consistent with modern community structures (Brinkman, 1990; Baszio, 1997a). Although this could indicate a genuine trend towards gigantism in ornithischians that is absent in theropods, it could also stem from taxonomic uncertainties around ornithischian tooth morphology. Theropod tooth morphologies are variable, often allowing for easy identification to a coarse or fine taxonomic resolution (Baszio, 1997b; Holtz, 2004; Makovicky & Norell, 2004; Norell & Makovicky, 2004; Currie, 2005b; Hendricx et al., 2015); however, dental morphology is highly conservative within Ornithischia, and teeth from different ornithischian clades (with the exception of hadrosaurids and ceratopsids) can be easily confused (Baszio, 1997b; Dodson et al., 2004; You & Dodson, 2004; Maryańska et al., 2004; Norman et al., 2004a–c; Vickaryous et al, 2004; Brown & Druckenmiller, 2011; Hudgins et al., 2022).

The qualitative and morphometric framework presented in this paper can provide an additional level of confidence when using ornithischian teeth to reconstruct the palaeocommunity sampled by a microsite, thus facilitating more rigorous tests of the hypothesis of bias against smaller taxa in the DPF. Furthermore, most palaeocommunity reconstructions do not subdivide ceratopsids and ankylosaurs into their respective constituent clades. This study offers a basis for distinguishing these constituent clades based on dental morphology, which will make it possible to improve the resolution of palaeocommunity reconstructions, better understand the relative abundances and distributions of ceratopsid and ankylosaur subclades, and test hypotheses pertaining to their biogeography and palaeoecology in the DPF.

### 4.3 Dietary niche partitioning

The sympatric coexistence of multiple herbivorous ornithischian taxa Laramidian ecosystems has been the subject of much palaeoecological research, particularly in the well-sampled DPF (Mallon et al., 2012; Mallon & Anderson, 2013, 2014a, b, 2015; MacLaren et al., 2017; Mallon, 2019; Hudgins et al., 2022; Wyenberg-Henzler, 2022; Wyenberg-Henzler et al., 2022). Most studies attribute this phenomenon to dietary niche partitioning, with different clades pursuing different dietary preferences and feeding strategies to avoid mutual competition. One way in which this can be achieved is through disparities in snout morphology. In modern megaherbivores, such as ungulates, animals with broad snouts tend to pursue non-selective diets while those with narrow snouts tend to pursue selective diets (Solounias et al., 1988; Mendoza et al., 2002; Mendoza & Palmqvist, 2007; Tennant & MacLeod, 2014; Ercoli & Armella, 2021). Although this pattern is not without exceptions, and many intermediate phenotypes demonstrating mixed dietary preferences exist, it may nevertheless provide insight into the dietary adaptations of ornithischian dinosaurs. Of the large-bodied taxa represented in the DPF, ankylosaurids have the broadest muzzles while ceratopsids have the narrowest, with nodosaurids and hadrosaurids representing intermediate phenotypes (Mallon & Anderson, 2013, 2014a; Mallon, 2019; Wyenberg-Henzler, 2022). Differences in dental morphology have been proposed to represent another basis for dietary niche partitioning, given the role of dentition in food processing (Mallon & Anderson, 2014b; Mallon, 2019; Hudgins et al., 2022).

Ankylosaur diet has long been an area of interest for vertebrate palaeoecologists. Historically, ankylosaurs were presumed to have consumed succulent (soft and engorged) plant matter based on their small, foliodont teeth (Russell, 1940; Weishampel, 1984; Galton, 1986); however, more recent evidence has suggested that ankylosaurs may have preferred fibrous (tough and rich with structural matter) diets. Ankylosaurs feature heavy dental macrowear compared to modern iguanids (Mallon & Anderson, 2014b), which possess similar tooth morphologies to ankylosaurs but pursue a florivorous (flower-based) diet (Correcher et al., 2023). Additionally, ankylosaurs have short, wide heads with large, square beaks, indicating that they were non-selective bulk feeders that likely consumed many different types of low-quality, high-fibre plants (Mallon & Anderson, 2013, 2014a; Mallon, 2019). They also possess ventrally deflected rostra (Mallon & Anderson, 2013) and small feeding envelopes (Mallon et al., 2013), which is similar to the condition seen in many modern ungulates. Although the grasses consumed by modern ungulates were not abundant in the Late Cretaceous, ankylosaurs might have consumed other edible ground cover, such as ferns. Additionally, ankylosaurs possessed relatively weak jaw musculature, indicating they masticated fibrous plant material less efficiently than ceratopsids or hadrosaurids (Mallon & Anderson, 2015). Ankylosaurids are assumed to have had an extensive digestive tract with symbiotic gut microbiota that partially compensated for the less efficient oral processing (Bakker, 1986; Mallon & Anderson, 2014a; Mallon, 2019). There are several well-established lines of evidence pointing toward niche partitioning between ankylosaurids and nodosaurids. Firstly, ankylosaurids possess shorter, boxier snouts than nodosaurids, indicating that the former were likely less selective while feeding than the latter (Mallon & Anderson, 2013, 2014a; Mallon, 2019). Additionally, the larger teeth found in nodosaurids have been argued to have provided an increased surface area for breaking down plant matter, allowing nodosaurids to swallow smaller food particles than their ankylosaurid counterparts (Mallon & Anderson, 2014b; Mallon, 2019). The results from the present study support this argument. In addition to possessing larger teeth, nodosaurids possess more complex crown ornamentation and more pronounced cingula than ankylosaurids (Table 4). These features would also increase the surface are of the nodosaurid teeth, effectively creating even more processing capacity than an enlarged ankylosaurid tooth would possess. However, there was still likely some niche overlap between the two families: ankylosaurids and nodosaurids were both limited to the same maximum feeding height (<1 m, Mallon et al., 2013), and both families possess dental microwear pitting associated with occasional fruit consumption (Mallon & Anderson, 2014b).

Ceratopsids have a complex masticatory apparatus, with a parrot-like beak formed by the rostral and predentary bones followed by a dental battery designed for vertical shearing (Ostrom, 1964, 1966). This masticatory apparatus, along with powerful bite forces and dental microwear, indicates that ceratopsids consumed tough, woody browse such as herbaceous angiosperms and gymnosperm saplings (Ostrom, 1966; Dodson et al., 2004; Mallon & Anderson, 2013, 2014a, b, 2015; Mallon et al., 2019). Evidence for niche partitioning within the Ceratopsidae has been limited (Mallon & Anderson, 2013, 2014a, b, 2015; Mallon et al., 2019). Mallon and Anderson (2014a) found a low degree of intra-family variation in snout morphology and hypothesized that the rostral bone, which is a synapomorphy of the Ceratopsia, acted as an evolutionary constraint. However, in another study published the same year, Mallon and Anderson (2014b) found that centrosaurine microwear included more scratches than that of chasmosaurines, indicating that the former may have consumed a more abrasive diet that required longer oral processing times. Both the qualitative and morphometric results of the present study support this conclusion. During mastication, the dental batteries of ceratopsids acted as shears, with individual tooth families acting as “mega-serrations” (Ostrom, 1966; Mallon & Anderson, 2014b). Thus, the smaller, rounded teeth of *Centrosaurus apertus* likely allowed it to process food more thoroughly than the larger, triangular teeth of *Chasmosaurus russelli*. Additionally, the primary ridge on ceratopsid teeth may have helped shape the mega-serrations and hold plant material in place during jaw occlusion (Ostrom, 1966; Mallon & Anderson, 2014b). The small, gracile primary ridges of *Ce. apertus* would have allowed more thorough food processing than the large, robust primary ridges of *Ch. russelli*. Furthermore, the fine denticles on *Ce. apertus* teeth represent an additional feature for food processing that was absent from *Ch. russelli*.

Although not examined in the present study, hadrosaurids played an important role as primary consumers in ecosystems such as that of the DPF (Mallon et al., 2013; Mallon & Anderson, 2013, 2014a, b, 2015; MacLaren et al., 2017; Mallon, 2019; Wyenberg-Henzler et al., 2021, 2022; Wyenberg-Henzler, 2022). Hadrosaurids generally had long snouts with dental batteries designed for crushing and shearing (Carrano et al., 1999; Mallon & Anderson, 2013, 2014a, b; Wyenberg-Henzler et al., 2022). This dental apparatus (Mallon & Anderson, 2014b), along with their intermediate rostral breadth (Mallon & Anderson, 2013, 2014a; Wyenberg-Henzler et al., 2021) and efficient and powerful jaw muscles (Mallon & Anderson, 2015), have led to the conclusion that hadrosaurids were dietary generalists. Additionally, hadrosaurids had a large feeding envelope that would have allowed them to access food that could not be accessed by ankylosaurs and ceratopsids (Mallon et al., 2013; Mallon, 2019). Within Hadrosauridae, it has been suggested that lambeosaurines preferred feeding closer to the ground due to their ventrally deflected beaks while the straighter beaks of hadrosaurines would have been better suited to reaching higher browse (Mallon & Anderson, 2013, 2014b; Mallon, 2019).

There have been comparatively few studies regarding the sympatric coexistence of small-bodied dinosaurs in well-studied ecosystems such as that preserved in the DPF (Mallon et al., 2013; Wyenberg-Henzler et al., 2021, 2022; Hudgins et al., 2022). The Jarman-Bell principle suggests the nutritional quality of an herbivore’s diet is inversely related to its body mass (Bell, 1971; Jarman, 1974). Several studies have suggested that large-bodied ornithischians may have undergone ontogenetic niche shifts during their lifespans (O’Gorman & Hone, 2012; Wyenberg-Henzler et al., 2021, 2022), such that juveniles competed with small-bodied ornithischians for soft, nutrient-rich food. Furthermore, *Stegoceras validum*, *Unescoceratops koppelhusae*, and the Dinosaur Park orodromine likely fed at the same height as adult ankylosaurs and ceratopsids (∼1 m; Mallon et al., 2013; Wyenberg-Henzler et al., 2021). However, Wyenberg-Henzler et al. (2021) demonstrated that, with the exceptions of leptoceratopsids and juvenile ceratopsids, small-bodied and juvenile large-bodied ornithishcians of different groups all had disparate snout morphologies, indicating that they likely had different dietary preferences. Generally speaking, pachycephalosaurids have shorter, broader snouts than thescelosaurids; thus, the former are interpreted as having pursued a non-selective bulk-feeding strategy while the latter are assumed to have had a more specialized diet. Hudgins et al. (2022) supported this hypothesis by arguing that the short tooth row and less heterodont dentition of *S. validum* would be better-suited to an indiscriminate bulk-feeding strategy than the longer tooth row and better-differentiated dentition of the thescelosaurid *T. neglectus*. While these conclusions are sound and likely represent general trends in ornithischian dental evolution, caution should be exercised when extending these inferences to the Dinosaur Park Formation ecosystem. The dentition of the Dinosaur Park orodromine is more similar to that of *S. validum* than that of *T. neglectus* (Table 4) (Brown et al., 2013b; Hudgins et al., 2022), meaning any niche partitioning likely depended on other characteristics, such as snout morphology. To date, frontals and dentaries are the only skull bones to have been described from the Dinosaur Park orodromine (Brown et al., 2013b), so further ecomorophology studies will have to wait until the cranium is better known.

Wyenberg-Henzler et al. (2021) found that leptoceratopsid and juvenile ceratopsid snout morphologies completely overlapped in ecomorphospace. This could, in part, be the result of the rostral bone placing an evolutionary constraint on snout morphology (Mallon & Anderson, 2014a), although it has also been suggested that both taxa possess a snout morphology specialized to exploit the same non-limiting food source (Wyenberg-Henzler et al., 2021). Nevertheless, there were likely some dietary differences between the two families, based on their divergent tooth morphologies (Ostrom, 1966; Tanoue et al., 2009; Wyenberg-Henzler et al., 2021). As mentioned previously, the dental batteries of ceratopsids were likely designed for shearing tough fibrous plants (Ostrom, 1966; Dodson et al., 2004; Mallon & Anderson, 2013, 2014a, b, 2015; Mallon et al., 2019; Wyenberg-Henzler et al., 2021); meanwhile, the more foliodont teeth of leptoceratopsids were probably better-suited for consuming more nutritious, less fibrous plant material (Wyenberg-Henzler et al., 2021). Varriale (2016) suggested that leptoceratopsids were unique among ornithischians in using circumpalinal mastication, a complex chewing mechanic that involves a rostral-to-caudal orbital motion of the mandible. This mode of mastication, which is similar to that seen in some mammals, would have brought teeth from the upper and lower jaws into precise occlusion. This, along with their deep dentaries (Mallon & Anderson, 2014a; Wyenberg-Henzler et al., 2021), would have allowed them to efficiently consume fibrous material despite their small size. The results from the present study reinforce these conclusions. Although *Unescoceratops koppelhusae* lacks the derived dental battery of ceratopsids, the prominent primary ridge and fine denticles on the mesial and distal carinae would have helped cut plant material during occlusion.

### 4.4 Future Research

The present study developed a framework for identifying isolated ornithischian teeth to a fine taxonomic resolution using a combination of qualitative morphological assessment and linear morphometrics. However, the specimens used in this study were exclusively from the DPF of Alberta, Canada, and the megaherbivores were specifically from Megaherbivore Assemblage Zone (MAZ)-1a (Mallon et al., 2012; Mallon, 2019). Thus, these taxa were roughly contemporaneous and would have likely interacted, potentially leading to niche partitioning that could have exerted selective pressures on dental morphology. Future studies could repeat this analysis in other fossiliferous spatio-temporally constrained systems (e.g., Hell Creek Formation, Horseshoe Canyon Formation) to determine whether similar frameworks for identifying isolated ornithischian teeth can be created. These frameworks could then be compared to that of the present study to assess their commonalities and identify any differences. Additionally, future microsite studies in the DPF could apply the framework from the present study to test its efficacy when working with isolated teeth that have been weathered during transportation and fossilization.

## 5 CONCLUSIONS

This study presents a novel framework for identifying ornithischian teeth using a combination of qualitative and morphometric methods. Qualitative methods were able to identify taxonomically useful features such as overall size, denticle morphology, crown ornamentation, and the morphology of the cingulum and primary ridge (if present). Morphometric methods (canonical variates analysis and PERMANOVA) also found significant separation among coarse and fine taxonomic groups based on 10 linear measurements. Using morphometrics at a finer taxonomic resolution (i.e. splitting Ankylosauria into its constituent families and Ceratopsidae into its constituent subfamilies) provided a more accurate confusion matrix (93.3% correctly identified) than working at a coarser taxonomic resolution (84.4% correctly identified) due to better variance partitioning. Using this combined approach, isolated ornithischian teeth can be diagnosed to a greater level of taxonomic precision than is typically achieved in microsite studies. Identifying ornithischian teeth to a finer taxonomic resolution may lead to an improved understanding of biogeography and palaeoecology of ornithischian dinosaurs, particularly within Ankylosauria and Ceratopsidae. Furthermore, the qualitative and morphometric results provide evidence for niche partitioning among the ornithischian taxa represented in the DPF. Future research could focus on expanding the dataset to include more ornithischian taxa to better understand within-clade dental variation. Additionally, future microsite studies in the DPF could apply this framework to test its efficacy when working with isolated teeth that have been weathered during transportation and fossilization.

## Data Availability

All code and data are available at: https://doi.org/10.5683/SP4/J2RKX7.

## Funding

Funding for this research was provided by NSERC and the Government of Alberta.

## Conflict of Interest

The authors declare no conflicts of interest.

## AUTHOR CONTRIBUTIONS

**Nathaniel E.D. Morley:** Conceptualization, Methodology, Software, Formal analysis, Investigation, Data curation, Writing – original draft, Visualization, Funding acquisition. **Taia Wyenberg-Henzler:** Methodology, Software, Formal analysis, Writing – review & editing, Visualization. **Michael Naylor Hudgins:** Conceptualization, Methodology, Writing – review & editing. **Corwin Sullivan:** Conceptualization, Writing – review & editing, Supervision, Funding acquisition.

## ACKNOWLEDGMENTS

[Additional acknowledgments will be added following review.] This paper was completed as part of an undergraduate research project by N.E.D. Morley at the University of Alberta under the supervision of C. Sullivan. The authors would like to thank the collections staff of the Royal Tyrrell Museum of Palaeontology and the University of Alberta Laboratory for Vertebrate Paleontology for granting access to their specimens facilitating research trips. The authors would also like to thank Caleb Brown and Jillian Richard (TMP), as well as Khoi Nguyen and Jordan Stock (UALVP), for providing photographs of specimens, and Caleb Brown for providing scan data for the orodromine dentary (TMP 1997.128.0002). Finally, the authors thank Caleb Brown and Darren Tanke (TMP), and Amy Cameron, Philip Currie, Christiana Garros, Lindsey Leighton, Khoi Nguyen, Mark Powers, Henry Sharpe, and Brandon Theurer (UALVP) for improving earlier drafts of this manuscript through their valuable insights and discussion.

## FUNDING INFORMATION

This project was funded by the Natural Sciences and Engineering Research Council of Canada [Undergraduate Student Research Award (USRA) and Canada Graduate Scholarships–Master’s program (CGS-M) awarded to N.E.D. Morley, and Discovery Grants RGPIN-2017-06246 and RGPIN-2023-04916 awarded to C. Sullivan] and the Government of Alberta, Canada [Alberta Graduate Excellence Scholarship awarded to N.E.D. Morley].

## CONFLICT OF INTEREST STATEMENT

The authors declare no conflicts of interest.

## DATA AVAILABILITY STATEMENT

All ornithischian tooth morphometric data, as well as the *R* scripts required to reproduce this analysis, are publicly available on N.E.D. Morley’s GitHub repository (https://github.com/nathanielmorley2000/dpf-ornithischian-teeth) and in a permanent repository on the UAlberta Research Data Collection on Borealis-Dataverse (https://doi.org/10.5683/SP4/J2RKX7). Scan data from the orodromine tooth are available from N.E.D. Morley upon reasonable request.

## SUPPORTING INFORMATION CAPTIONS

**Appendix S1.** Appendix with Supporting Figures S1–S2, Supporting Tables S1–S11, and Supporting References.

## Notes

https://doi.org/10.5683/SP4/J2RKX7

### Competing Interest Statement

The authors have declared no competing interest.

