## Appendix S1 for "Dental morphology and morphometrics of non-hadrosaurid ornithischian dinosaurs from the Dinosaur Park Formation of Alberta, Canada"

**Correspondence:** Nathaniel E.D. Morley, Department of Earth and Atmospheric Sciences, University of Alberta, Edmonton, AB, Canada. Email: nmorley@ualberta.ca


**This supporting information file includes:**

Supporting Figures S1–S2
Supporting Tables S1–S11
Supporting References

**Other supporting files for this manuscript include:**

Supporting Data S1

### 1 | SUPPORTING FIGURES

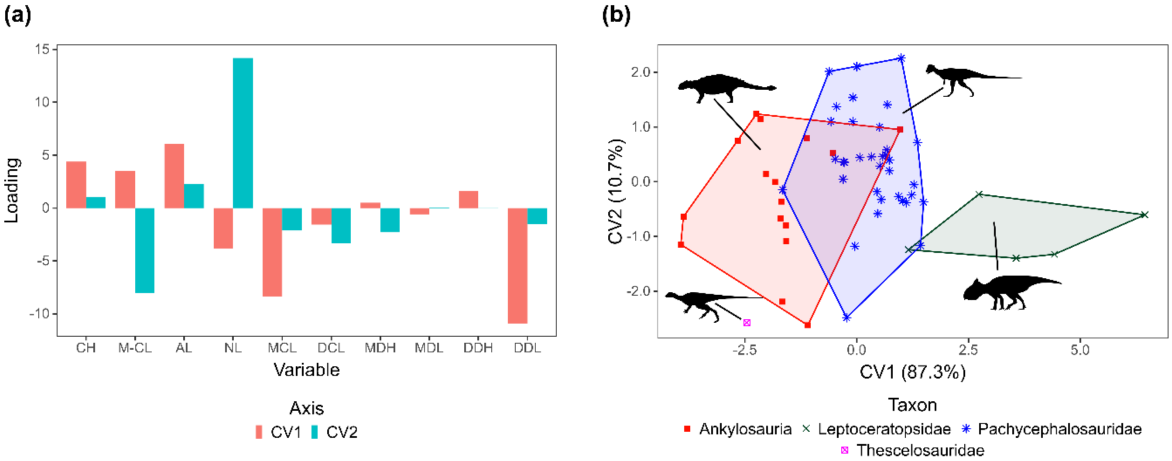


**FIGURE S1.** Canonical variates analysis output for 10 linear morphometric measurements of ornithischian teeth, excluding ceratopsids, at a coarse taxonomic level. The first two axes collectively explain 98% of the morphological variation among ornithischian teeth (Table S4). Loadings plot showing the relative contributions of the individual linear measurements to the first two canonical variates (a). The numerical loadings of all axes, including those not shown here, are presented in Table S5. Ordination showing the distribution of different teeth, separated by taxon, in morphospace (b). Silhouettes were acquired from PhyloPic (https://www.phylopic.org/); sources for individual silhouettes are listed in Table S11.

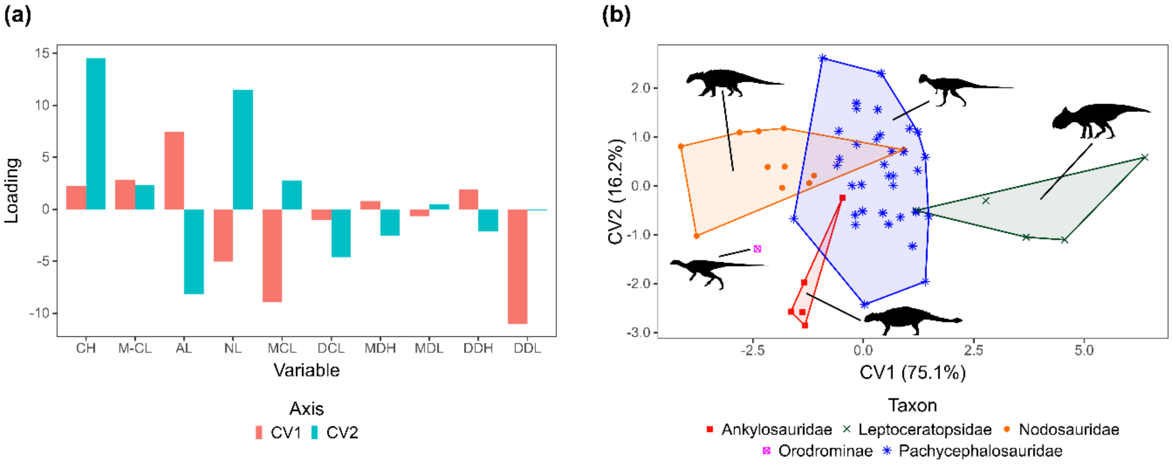


**FIGURE S2.** Canonical variates analysis output for 10 linear morphometric measurements of ornithischian teeth, excluding ceratopsids, at a coarse taxonomic level. The first two axes collectively explain over 91% of the morphological variation among ornithischian teeth (Table S4). Loadings plot showing the relative contributions of the individual linear measurements to the first two canonical variates (a). The numerical loadings of all axes, including those not shown here, are presented in Table S8. Ordination showing the distribution of different teeth, separated by taxon, in morphospace (b). Silhouettes were acquired from PhyloPic (https://www.phylopic.org/); sources for individual silhouettes are listed in Table S11.

### 2 | SUPPORTING TABLES

**TABLE S1**. A complete alphabetized list of all *R* packages used in this study, along with their version number and corresponding citations. The scripts were executed in *R* v. 4.5.2 (R Core Team, 2025) using *RStudio* v. 2025.9.2-418 (Posit Team, 2025).

| Package | Version | Reference |
| --- | --- | --- |
| dplyr | 1.2.1 | Wickham et al. (2026) |
| ggord | 1.1.8 | Beck and Mikryukov (2024) |
| ggplot2 | 4.0.3 | Wickham (2016) |
| MASS | 7.3.65 | Venables and Ripley (2002) |
| openxlsx | 4.2.8.1 | Schauberger and Walker (2025) |
| pcaMethods | 2.2.0 | Stacklies et al. (2007) |
| plyr | 1.8.9 | Wickham (2011) |
| purrr | 1.2.0 | Wickham and Henry (2025) |
| readxl | 1.5.0.1 | Wickham and Bryan (2026) |
| rphylopic | 1.7.0 | Gearty and Jones (2023) |
| svglite | 2.2.2 | Wickham et al. (2025a) |
| tibble | 3.3.0 | Müller and Wickham (2025) |
| tidyr | 1.3.2 | Wickham et al. (2025b) |
| vegan | 2.7-2 | Oksanen et al. (2025) |

**TABLE S2.** Loadings for CVA based on 10 linear measurements of ornithischian teeth at a coarse taxonomic resolution.

| | CV1 | CV2 | CV3 | CV4 |
| --- | --- | --- | --- | --- |
| CH | 0.9920 | 2.2343 | 3.9783 | 5.7335 |
| M-CL | -6.7388 | 1.6807 | -11.2574 | -1.1020 |
| AL | 1.7232 | 6.9684 | 3.5037 | 2.6579 |
| NL | -1.9544 | 0.3026 | 0.7025 | -0.4255 |
| MCL | -4.0589 | -9.2409 | -4.1853 | 3.8954 |
| DCL | -0.7101 | 4.2855 | -4.8019 | -7.0274 |
| MDH | -0.5333 | 2.3116 | -0.9018 | 0.3832 |
| MDL | 1.7043 | 2.2702 | 1.9836 | -0.8084 |
| DDH | -1.2873 | -0.9534 | 0.2573 | 4.0904 |
| DDL | -0.2333 | -4.3758 | -1.7113 | -3.4060 |

**TABLE S3.** Loadings for CVA based on 10 linear measurements of ornithischian teeth at a fine taxonomic resolution.

| | CV1 | CV2 | CV3 | CV4 | CV5 | CV6 |
|---|---|---|---|---|---|---|
| CH | -2.4531 | -5.4631 | 1.3860 | 14.9700 | 4.3619 | -7.0879 |
| M-CL | 5.2378 | -8.0740 | -0.4895 | 5.4038 | -11.1332 | 0.4963 |
| AL | -0.1957 | 4.5336 | -8.1304 | -3.6837 | 3.6813 | -2.0288 |
| NL | 1.0787 | -2.4374 | -0.0174 | 0.9226 | 0.6814 | 0.3145 |
| MCL | 1.2477 | -5.0232 | 9.0017 | -2.9483 | -4.6648 | -3.9599 |
| DCL | -0.4244 | 0.3153 | -5.0292 | -2.6089 | -4.7845 | 7.3120 |
| MDH | 0.7082 | 0.2566 | -2.5907 | -0.7629 | -0.8449 | -0.2452 |
| MDL | -0.0464 | 1.7197 | -1.8479 | 2.5054 | 2.1911 | 0.6831 |
| DDH | 0.7917 | -0.4902 | 0.4041 | -2.6446 | 0.1332 | -3.8580 |
| DDL | 3.2309 | 0.7049 | 4.5411 | 1.0927 | -1.6770 | 3.2117 |

**TABLE S4.** Proportions of trace for CVA based on 10 linear measurements of ornithischian teeth, excluding ceratopsids, at coarse and fine levels of taxonomic resolution.

| Resolution | CV1 | CV2 | CV3 | CV4 |
|---|---|---|---|---|
| Coarse | 0.8737 | 0.1074 | 0.0189 | |
| Fine | 0.7508 | 0.1616 | 0.0739 | 0.0137 |

**TABLE S5.** Loadings for CVA based on 10 linear measurements of ornithischian teeth, excluding ceratopsids, at a coarse taxonomic resolution.

| | **CV1** | **CV2** | **CV3** |
|---|---|---|---|
| CH | 4.3801 | 1.0662 | -0.105 |
| M-CL | 3.532 | -8.0511 | 1.4031 |
| AL | 6.0535 | 2.2967 | 2.531 |
| NL | -3.8535 | 14.1862 | 10.9043 |
| MCL | -8.3709 | -2.1321 | -5.0249 |
| DCL | -1.5624 | -3.3589 | -2.8648 |
| MDH | 0.5008 | -2.2949 | 1.0115 |
| MDL | -0.5806 | 0.0527 | -1.1202 |
| DDH | 1.6063 | -0.0399 | 4.6076 |
| DDL | -10.9078 | -1.5084 | -4.0435 |

**TABLE S6.** Omnibus PERMANOVA run using the Mahalanobis distance measure over 10,000 iterations using 10 linear measurements of ornithichian teeth, excluding ceratopsids, at a coarse taxonomic resolution. Thescelosauridae were excluded from the dataset based on their low specimen count ($n = 1$).

| **Variation** | ***df*** | ***SS*** | $R^2$ | ***F*** | ***p*** |
|---|---|---|---|---|---|
| Group | 2 | 47.3 | 0.09 | 2.49 | $< 0.001$ |
| Residual | 53 | 502.7 | 0.91 | | |
| Total | 55 | 550.0 | 1.00 | | |

**TABLE S7.** Post hoc pairwise PERMANOVA based on the results of the coarse resolution omnibus PERMANOVA, excluding ceratopsids (Table S6). Thescelosauridae were excluded from the dataset based on their low specimen count ($n = 1$).

| **Comparison** | ***F*** | $R^2$ | ***p*** | **Holm-adjusted *p*** |
|---|---|---|---|---|
| Ankylosauria/Leptoceratopsidae | 1.81 | 0.09 | 0.004 | 0.004 |
| Ankylosauria/Pachycephalosauridae | 3.19 | 0.06 | 0.001 | 0.003 |
| Leptoceratopsidae/Pachycephalosauridae | 2.58 | 0.06 | 0.002 | 0.004 |

**TABLE S8.** Loadings for CVA based on 10 linear measurements of ornithischian teeth, excluding ceratopsids, at a fine taxonomic resolution.

| | **CV1** | **CV2** | **CV3** | **CV4** |
|---|---|---|---|---|
| CH | 2.2289 | 14.5538 | -7.5947 | 5.547 |
| M-CL | 2.8213 | 2.3035 | -10.7463 | 4.5904 |
| AL | 7.4309 | -8.1365 | 7.8982 | -1.4572 |
| NL | -5.0235 | 11.4815 | 9.8828 | 12.5201 |
| MCL | -8.9249 | 2.7855 | -4.5498 | -3.4094 |
| DCL | -1.0106 | -4.6029 | -1.2436 | -3.9944 |
| MDH | 0.7792 | -2.5233 | -1.1017 | 0.6475 |
| MDL | -0.656 | 0.5172 | -0.3042 | -0.9765 |
| DDH | 1.9215 | -2.1383 | 1.4496 | 3.9801 |
| DDL | -11.0124 | -0.0894 | -2.0733 | -3.679 |

**TABLE S9.** Omnibus PERMANOVA run using the Mahalanobis distance measure over 10,000 iterations using 10 linear measurements of ornithichian teeth, excluding ceratopsids, at a fine taxonomic resolution. Orodrominae were excluded from the dataset based on their low specimen count ($n = 1$).

| **Variation** | $df$ | $SS$ | $R^2$ | $F$ | $p$ |
|---|---|---|---|---|---|
| Group | 3 | 64.8 | 0.12 | 2.32 | $< 0.001$ |
| Residual | 52 | 485.2 | 0.88 | | |
| Total | 55 | 550.0 | 1.00 | | |

**TABLE S10.** Post hoc pairwise PERMANOVA based on the results of the fine resolution omnibus PERMANOVA, excluding ceratopsids (Table S8). Orodrominae were excluded from the dataset based on their low specimen count ($n = 1$).

| **Comparison** | $F$ | $R^2$ | $p$ | **Holm-adjusted** $p$ |
|---|---|---|---|---|
| Ankylosauridae/Nodosauridae | 1.30 | 0.09 | 0.129 | 0.267 |
| Ankylosauridae/Leptoceratopsidae | 1.00 | 0.11 | 1.000 | 1.000 |
| Ankylosauridae/Pachycephalosauridae | 2.46 | 0.06 | 0.002 | 0.010 |
| Nodosauridae/Leptoceratopsidae | 1.35 | 0.09 | 0.089 | 0.267 |
| Nodosauridae/Pachycephalosauridae | 2.79 | 0.06 | 0.001 | 0.006 |
| Leptoceratopsidae/Pachycephalosauridae | 2.58 | 0.06 | 0.002 | 0.010 |

**TABLE S11.** Sources and licenses for dinosaur silhouettes acquired from PhyloPic (https://www.phylopic.org/) figured in this study. Silhouettes were downloaded from the PhyloPic API using the “rphylopic” package in *R* (Gearty & Jones, 2023).

| Representative taxon | Listed name | Artist | License | Source |
| --- | --- | --- | --- | --- |
| Therapoda | *Tyrannosaurus rex* | Manuel Brea Lueiro | CC0 1.0 | https://www.phylopic.org/images/6a38b924-85c4-46b6-a04a-0e53f2f4d77f/tyrannosaurus-rex |
| Stegosauria | *Stegosaurus* | Andrew A. Farke | CC BY 3.0 | https://www.phylopic.org/images/173f44e3-2db7-4c98-b41f-6ab58093a145/stegosaurus |
| Ankylosauridae | *Ankylosaurus magniventris* | Itai Fein | CC0 1.0 | https://www.phylopic.org/images/8a8a2525-e97d-4505-8085-7958f8d36137/ankylosaurus-magniventris |
| Nodosauridae | *Edmontonia rugosidens* | Scott Hartman | CC BY-NC-SA 3.0 | https://www.phylopic.org/images/af64af4c-5a03-4218-b9fe-440253fd51ae/edmontonia-rugosidens |
| Orodrominae | *Orodromeus makelai* | Pete Bucholz | CC BY-SA 3.0 | https://www.phylopic.org/images/a2d67964-3dac-49ae-b9ca-a1185d4883ee/orodromeus-makelai |
| Thescelosaurinae | *Thescelosaurus neglectus* | Caleb Brown | CC BY-SA 3.0 | https://www.phylopic.org/images/b7879e57-baca-4cd2-83c5-e85e8971a85f/thescelosaurus-neglectus |
| Saurolophinae | *Hadrosaurus foulkii* | Modified from Will Toosey | CC BY 4.0 | https://www.phylopic.org/images/3bcbe8d3-a5e2-4d3e-b641-8fcb5be5c0e3/hadrosaurus-foulkii |
| Lambeosaurinae | *Lambeosaurus lambei* | Will Toosey | CC BY 4.0 | https://www.phylopic.org/images/3df190f3-72ef-4cc9-9321-973e63e9825f/lambeosaurus-lambei |
| Leptoceratopsidae | *Leptoceratops apertus* | Andrew A. Farke | CC BY 3.0 | https://www.phylopic.org/images/a2eb8d99-65d3-4434-be20-49f3a8269c12/leptoceratops-gracilis |
| Centrosaurinae | *Centrosaurus apertus* | Tasman Dixon | CC0 1.0 | https://www.phylopic.org/images/141e2aa7-d6a2-4b28-a347-322f7fbe5f9c/centrosaurus-apertus |
| Chasmosaurinae | *Chasmosaurus belli* | Matthew Dempsey | CC BY 4.0 | https://www.phylopic.org/images/9738fe4f-f60b-4f76-a014-f0cf4478d368/chasmosaurus-belli |
| Pachycephalosauridae | *Stegoceras validum* | Scott Hartman | CC BY-NC-SA 3.0 | https://www.phylopic.org/images/e9863a6d-b128-4d8a-9d2e-e92cf77e92e6/stegoceras-validum |

*Note.* License abbreviations: CC0 1.0, CC0 1.0 Universal (https://creativecommons.org/publicdomain/zero/1.0/); CC BY 3.0, Attribution 3.0 Unported (https://creativecommons.org/licenses/by/3.0/); CC BY-NC-SA 3.0, Attribution-NonCommercial-ShareAlike 3.0 Unported (https://creativecommons.org/licenses/by-nc-sa/3.0/); CC BY-SA 3.0, Attribution-ShareAlike 3.0 (https://creativecommons.org/licenses/by-sa/3.0/); CC BY 4.0, Attribution 4.0 International (https://creativecommons.org/licenses/by/4.0/).

### 3 | SUPPORTING REFERENCES


Beck, M., & Mikryukov, V. (2024). ggord: Ordination plots with ggplot2 (R package version 1.1.8) [Computer software]. Zenodo. https://doi.org/10.5281/zenodo.12763056

Gearty, W., & Jones, L. A. (2023). rphylopic: An R package for fetching, transforming, and visualising PhyloPic silhouettes. *Methods in Ecology and Evolution*, *14*(11), 2700–2708. https://doi.org/10.1111/2041-210X.14221

Oksanen, J., Simpson, G., Blanchet, F., Kindt, R., Legendre, P., Minchin, P., O'Hara, R., Solymos, P., Stevens, M., Szoecs, E., Wagner, H., Barbour, M., Bedward, M., Bolker, B., Borcard, D., Carvalho, G., Chirico, M., De Caceres, M., Durand, S., …, Weedon, J. (2025). vegan: Community ecology package (R package version 2.7-2) [Computer software]. CRAN. https://doi.org/10.32614/CRAN.package.vegan

Müller, K., & Wickham, H. (2025). tibble: Simple data frames (R package version 3.3.0) [Computer software]. CRAN. https://doi.org/10.32614/CRAN.package.tibble

Posit Team. (2025). RStudio: Integrated development environment for R (Version 2025.9.2-418) [Computer software]. Posit Software, PBC. http://www.posit.co/.

R Core Team. (2025). R: A language and environment for statistical computing (Version 4.5.2) [Computer software]. R Foundation for Statistical Computing. https://www.R-project.org/

Schauberger, P., & Walker, A. (2025). openxlsx: Read, write and edit xlsx files (R package version 4.2.8.1) [Computer software]. CRAN. https://doi.org/10.32614/CRAN.package.openxlsx

Stacklies, W., Redestig, H., Scholz, M., Walther, D., & Selbig, J. (2007). pcaMethods–a bioconductor package providing PCA methods for incomplete data. *Bioinformatics*, *23*(9), 1164–1167. https://doi.org/10.1093/bioinformatics/btm069

Venables, W. N., & Ripley, B. D. (2002). Modern applied statistics with S (4th ed.). Springer. https://doi.org/10.1007/978-0-387-21706-2

Wickham, H. (2011). The split-apply-combine strategy for data analysis. *Journal of Statistical Software*, *40*(1), 1–29. https://doi.org/10.18637/jss.v040.i01

Wickham, H. (2016). ggplot2: Elegant graphics for data analysis (1st ed.). Springer-Verlag. https://doi.org/10.1007/978-3-319-24277-4

Wickham, H., & Bryan, J. (2026). readxl: Read Excel files (R package version 1.5.0.1) [Computer software]. CRAN. https://doi.org/10.32614/CRAN.package.readxl

Wickham, H., François, R., Henry, L., Müller, K., & Vaughan, D. (2026). dplyr: A grammar of data manipulation (R package version 1.2.1) [Computer software]. CRAN. https://doi.org/10.32614/CRAN.package.dplyr

Wickham, H., & Henry, L. (2025). purrr: Functional programming tools (R package version 1.2.0) [Computer software]. CRAN. https://doi.org/10.32614/CRAN.package.purrr

Wickham, H., Henry, L., Pedersen, T., Luciani, T., Decorde, M., & Lise, V. (2025a). svglite: An 'SVG' graphics device (R package version 2.2.2) [Computer software]. CRAN. https://doi.org/10.32614/CRAN.package.svglite

Wickham, H., Vaughan, D., & Girlich, M. (2025b). tidyr: Tidy messy data (R package version 1.3.2) [Computer software]. CRAN. https://doi.org/10.32614/CRAN.package.tidyr
